# Menstrual Cycle Dynamics Shape Sleep Spindle Expression and Emotional Memory Consolidation

**DOI:** 10.64898/2026.11.30.770343

**Authors:** Allison B. Morehouse, Ali Ekhlasi, Alessandra Shuster, Andres A. Peña, Jing Zhang, Marie Gombert Labedens, Elisabet Alzueta, Negin Sattari, Peremoboere T. Uzoigwe, Yunke Chen, Temilade Adekoya, Paola Malerba, Fiona C. Baker, Katharine C. Simon, Sara C. Mednick

**Author notes:** Correspondence should be addressed to: Sara C. Mednick.

## Abstract

Sex hormones fluctuate substantially across the menstrual cycle, yet the role of these endogenous hormonal rhythms in female sleep physiology and behavior remains poorly understood. To address this gap, we employed a four-visit, within-subject design in 69 healthy women (18–35 years) to examine whether salivary hormone levels at four menstrual cycle phases (menses, peri-ovulatory, mid-luteal and late-luteal) were associated with polysomnographically-recorded overnight sleep and emotional memory consolidation. We specifically focused on sleep spindles (12–15 Hz thalamocortical oscillations), which have been shown to facilitate emotional memory consolidation. We found that sleep spindle density peaked during the mid-luteal phase, when progesterone and estradiol are concurrently elevated, and was lowest during the low-hormone menses phase. Similarly, the relation between progesterone and estradiol levels and spindles differed between these menstrual phases. Critically, the menstrual cycle systematically modulated the relation between spindles and emotional memory. During high-hormone peri-ovulatory and mid-luteal phases, spindle-dependent memory consolidation was biased toward less negative content, whereas during menses, spindles increased consolidation for more negative content. These results provide the first evidence of a tight integration of sleep spindles with hormonal rhythms during the menstrual cycle that may underlie dynamic valence shifts in emotional memory processing in females.

## Introduction

Sex hormones fluctuate substantially across the menstrual cycle, and their receptors are widely distributed across brain regions critical for memory and emotion – including the hippocampus, amygdala, thalamus, and prefrontal cortex^1–6^. Throughout the brain, estrogens and progestogens play a critical role in synaptic plasticity, modulation of neuronal signaling, and functional network connectivity^1–3,7–10^. As such, they may also impact cognitive function, stress reactivity, and mood regulation^2,8,11–13^, providing a compelling biological basis for menstrual cycle influences on memory and emotional processing. Notably, sleep is also an important regulator of psychobiological processes, cognitive function, and emotions^14–16^. Yet, despite this mechanistic foundation, how naturally occurring hormonal rhythms shape sleep physiology and sleep-dependent emotional memory consolidation has not been examined. Elucidating these interactions may reveal sleep physiology as a mechanistic link between endogenous hormonal variation and individual differences in emotional memory processing in women.

Hormonal trajectories follow a general pattern across the menstrual cycle – with estradiol rising through the follicular phase and peaking at ovulation, and progesterone surging during the luteal phase before falling sharply right before menses^4,17,18^.

However, the magnitude and timing of these fluctuations vary substantially across individuals^19,20^. This variability poses a fundamental challenge for identifying how hormonal dynamics shape brain function, specifically, differences between women can obscure changes that occur within the same woman over time. Prior studies using one or two within-subject visits and between-subject designs have provided an important foundation for characterizing menstrual cycle-related fluctuations^12,21–26^, though low sampling and between-subject designs cannot capture the dynamic within-subject hormonal fluctuations that shape female brain function^27^.

These limitations have motivated a recent shift towards intensive within-subject designs, in which women are sampled repeatedly across the menstrual cycle. For example, neuroimaging studies confirm that there are menstrual cycle-related changes in functional connectivity and hippocampal structure^28–33^, but the impact of this network reorganization on behavior remains largely unknown. The subset of these studies that included behavioral measures found no variability in sustained attention or working memory across the menstrual cycle^31,34^. The significance of cognitive performance stability in the context of massive sex hormone-modulated brain dynamics is striking and requires further investigation. Interestingly, emotional mood does fluctuate across the menstrual cycle, with the falling and low-hormone phases associated with greater negative affect relative to the high-hormone phases^31,35–37^. This suggests that emotional processes may be particularly sensitive to hormonal dynamics. Few studies have examined emotional memory – a process at the intersection of cognition and mood – across the menstrual cycle, or the neural mechanisms that may support performance^12,13,26,38^.

The preferential encoding and consolidation of emotionally salient information – emotional memory – is adaptive for survival and emotion regulation^16,39–43^. Studies examining emotional memory across the menstrual cycle have yielded inconsistent findings^12,13,26,38^, likely due to small samples, self-reported menstrual phase, and between-subject designs that obscure critical within-person hormonal dynamics.

Moreover, existing studies do not control for the intervening nights of sleep between encoding and retrieval^12,13,26,38^ despite sleep’s established role in emotional memory consolidation^14,44,45^. Specifically, non-rapid eye movement (NREM) sleep spindles (brief bursts of thalamocortical oscillatory activity at 12–15 Hz) have been found to play a causal role in enhancing emotional memories^46–48^ through coordinated thalamic– hippocampal–cortical interactions, which may reflect the reactivation of memory representations during sleep spindle events^15,44,45,49–54^. Intriguingly, NREM sigma activity (frequency band encompassing spindles) has been shown to consistently fluctuate across the menstrual cycle^21,22^. Thus, there is a pivotal gap in the literature as to whether hormonal fluctuations across the menstrual cycle impact sleep spindles and sleep-dependent emotional memory consolidation.

The present work used a large-scale, within-subject design to investigate (a) how naturally occurring hormonal fluctuations across the menstrual cycle are associated with changes in sleep spindles, and (b) how menstrual cycle-driven changes in sleep spindles predict overnight emotional memory consolidation. Participants (n=69) visited the lab at four menstrual cycle phases (menses: low hormone, peri-ovulatory: high estrogen, low progesterone, mid-luteal: high estrogen and progesterone, and late-luteal: declining hormones). At each visit, participants encoded pictures of negative and neutral valenced images, followed by an immediate memory test, a night of sleep monitored with polysomnography, and in the morning a delayed memory test along with sex hormone sampling (see Figure 1). We examined whether menstrual phase and circulating sex hormone levels (e.g., estradiol, progesterone) predict sleep spindle density and whether spindles, in turn, predict the selective overnight consolidation of negative compared to neutral information. To our knowledge, this is the first large-scale, systematic within-subject investigation of how endogenous sex hormone fluctuations across the menstrual cycle are related to sleep physiology – particularly sleep spindles – and, in turn, emotional memory consolidation. By jointly examining hormones, sleep physiology, and emotional memory within the same individuals across the menstrual cycle, this study tests a candidate pathway linking hormonal rhythms, sleep microstructure, and the overnight selective consolidation of emotionally salient information.

**Figure 1.**
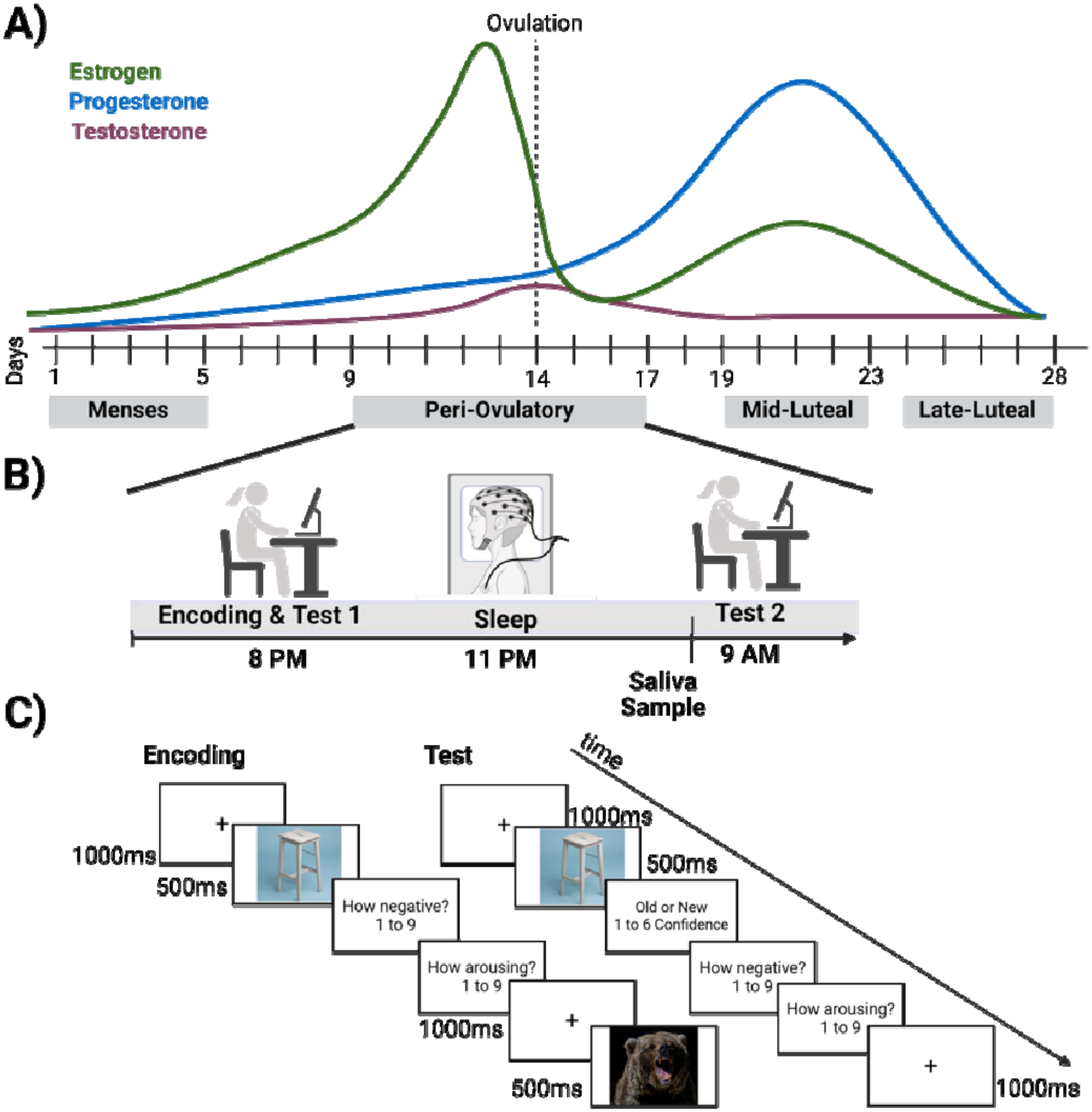
Hormones Schematic, Study Visit Timing and Timeline, Emotional Pictures Task. **(A) Schematic of sex hormone trajectories.** Estrogen (green), progesterone (blue), and testosterone (purple) are shown along a typical menstrual cycle. The timing of the four study visits is also indicated in black text. **(B) Emotional pictures task timeline at each visit.** Participants completed the encoding session for the emotional pictures task followed by an initial recognition test for half of the pictures in the evening. Participants then slept in the lab with polysomnography. The following morning, participants provided a saliva sample before completing the second recognition test on the other half of the pictures. This study timeline was repeated at each visit with new emotional pictures. **(C) Emotional pictures task paradigm.** This figure depicts the timing and sequence of stimuli presented during encoding and testing. Figure created with BioRender.

Throughout this manuscript, we may use females and women interchangeably, yet we are focused on biological sex rather than gender. We use these terms to describe participants based on their biological sex and acknowledge that sex and gender are distinct constructs.

## Results

Healthy, naturally cycling females (n = 69, ages 18–35 years) participated in a four-visit, repeated-measures, within-subject design in which each visit was timed to a distinct menstrual cycle phase (menses, peri-ovulatory, mid-luteal and late-luteal). The first visit was counterbalanced across menstrual phases, and each participant had an adaptation overnight visit to control for first-night effects. At each visit, participants encoded negative and neutral pictures with immediate and delayed memory tests before and after a polysomnography-monitored overnight sleep, respectively (see Methods). Our primary behavioral outcome was the overnight emotional memory trade-off calculated as a trade-off score between overnight changes in memory for neutral and negative pictures, which measured the degree of negative emotional memory bias at each phase within each woman. Leveraging the within-subject design, we examined relative, within-woman fluctuations across the menstrual cycle by z-scoring all variables of interest within each participant, rather than using the absolute differences between menstrual phases.

### Confirmation of Menstrual Phase by Sex Hormone Profiles

Salivary sex hormones were collected once for each of the four experimental visits for a subset of participants (n= 46) (see Data Reduction and Cleaning and Experimental Visits and Menstrual Cycle Classification for more information). Based on characteristic, or expected milestones and sex hormone fluctuations (Figure 1A)^4^, we confirmed menstrual phase categorization across visits (Figure 2A). We found an overall effect of menstrual phase on estradiol (F(3, 40.8) = 4.79, p=.005), with follow-up pairwise comparisons indicating that this effect was driven by higher estradiol during the peri-ovulatory (β = .65, p_adj_ = .006) and mid-luteal (β = .741, p_adj_ = .006) phases compared to during menses. Estradiol elevation during the peri-ovulatory phase validates our methodological goal of assessing females during the peri-ovulatory window of the follicular phase (the days surrounding ovulation), a period that encompasses the peak of estradiol (approximately 1–2 days before ovulation; Figure 2A) in the absence of elevated progesterone.

**Figure 2.**
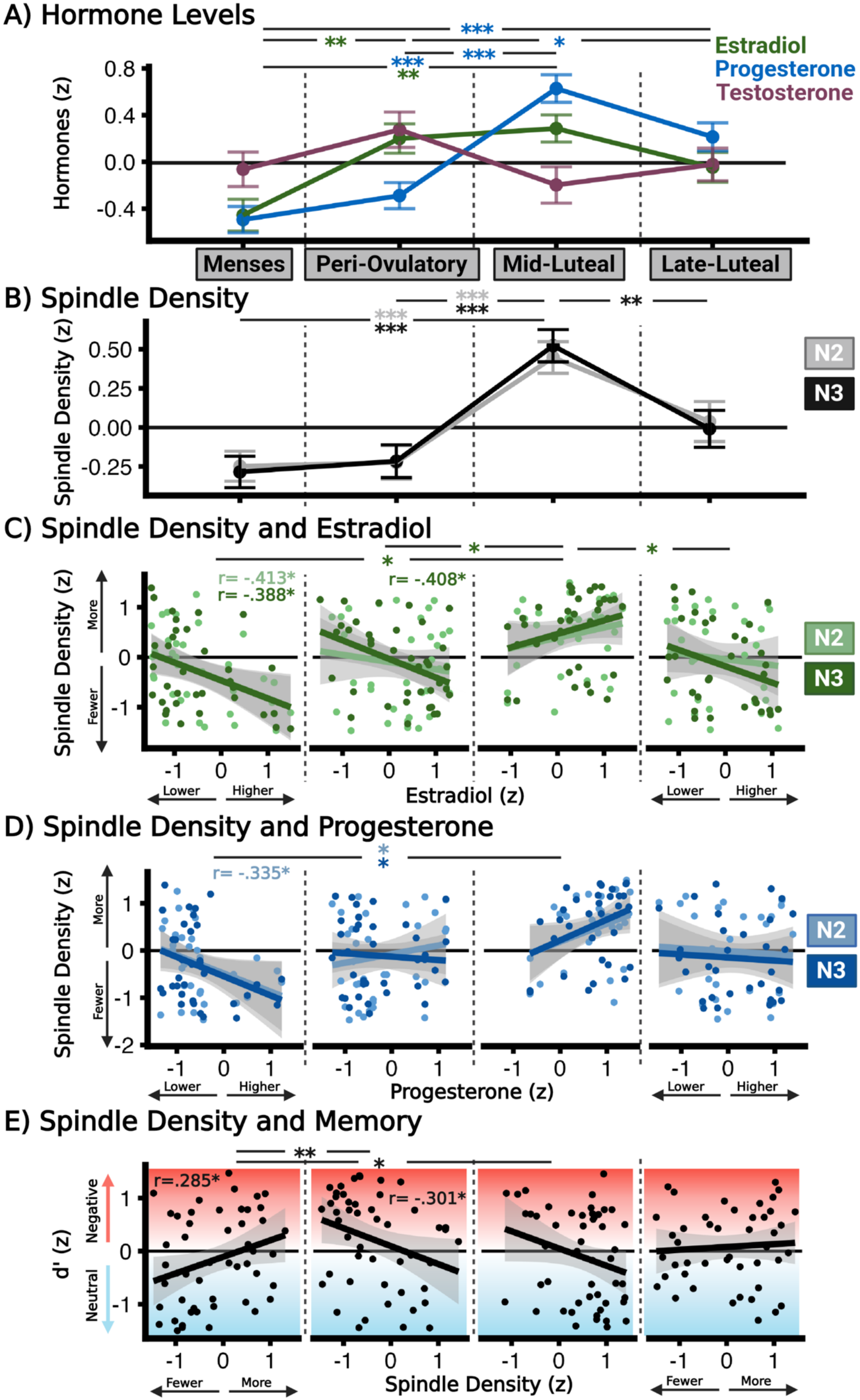
Within-subject menstrual phase interactions between sex hormones, sleep spindles, and sleep-dependent emotional memory. All measures are z-scored within participant across four menstrual phases (menses, peri-ovulatory, mid-luteal, and late-luteal) delineated by grey vertical dotted lines. Values greater than zero indicate increases from the participant’s own mean and decreases are values less than zero. Asterisks indicate statistically significant differences across visits after Benjamini-Hochberg corrections (*p_adj_ < .05, **p_adj_ < .01, ***p_adj_ < .001), and colored asterisks indicate measure or sleep stage. Horizontal black lines above panels mark significant pairwise differences between menstrual phases. **(A) Salivary sex hormones**. Mean within-subject z-scored (± SEM) estradiol (green), progesterone (blue), and testosterone (purple) levels (y-axis) across the four menstrual phases (x-axis). **(B) Spindle density**. Mean within-subject z-scored (± SEM) fronto-central spindle density (y-axis) in N2 (grey) and N3 (black) across the four menstrual phases (x-axis). **(C, D) Associations between spindle density and estradiol (C) and progesterone (D) levels.** For each menstrual phase panel, within-subject z-scored estradiol (C) and progesterone (D) are shown on the x-axis and within-subject z-scored spindle density is shown on the y-axis for N2 (C: light green; D: light blue) and N3 (C: dark green; D: dark blue). Solid lines within the plots show linear fits and shading shows the 95% confidence interval. Displayed r values mark significant within-phase correlations, and the color indicates the corresponding sleep stage. Black lines above the plots indicate significant differences in slopes from the menstrual phase and hormone interaction models. Note the differences in slopes in spindle interactions with sex hormones between menses and mid-luteal. **(E) Associations between spindle density and overnight emotional memory trade-off.** Within-subject z-scored NREM spindle density (x-axis) and overnight emotional memory trade-off (d’; y-axis) are shown for each menstrual phase. Values above zero on the y-axis (red shading) represent a bias towards greater negative information; values below zero on the y-axis (light blue shading) represent a bias towards greater neutral information. Solid lines within the plots show linear fits and shading shows the 95% confidence interval. Displayed r values mark significant within-phase correlations, black lines above the plots indicate significant differences in slopes from the menstrual phase and spindle density interaction models. Note the differences in slopes in spindle interactions with memory between menses (low hormone) and high hormone phases (peri-ovulatory and mid-luteal).

We also found the expected overall effect of menstrual phase on progesterone (F(3, 40.5) = 17, p<.001; Figure 2A), reflected in higher progesterone during mid-luteal relative to menses (β = 1.12, p_adj_ <.001) and peri-ovulatory (β = .916, p_adj_ <.001) and in late-luteal relative to menses (β = .707, p_adj_ <.001) and peri-ovulatory (β = .502, p_adj_ =.019).

We did not find a significant overall menstrual phase effect for testosterone (F(3, 31.4) = 1.24, p=.312; Figure 2A) and all pairwise comparisons between menstrual phases were non-significant (all p_adj_ > .370). Although testosterone did not statistically fluctuate across the menstrual cycle, the expected trend for higher testosterone around ovulation^55^ can be visually observed in Figure 2A. For the full results table of pairwise comparisons of sex hormones across the menstrual cycle, see Supplemental Materials Table S2.

### Menstrual Phase Modulation of Relative Spindle Density

We investigated differences across the menstrual cycle in relative spindle density during non-rapid eye movement (NREM) stages N2 and N3 (see Supplemental Materials Figure S1 and Table S3). We found an overall effect of menstrual phase on relative spindle density in the frontal region (N2: F(3, 56.1) = 7.75, p < .001; N3: F(3, 56.1) = 7.13, p < .001), with significantly increased relative spindle density in mid-luteal phase compared to all other phases: menses (N2: β = .749, p_adj_ < .001; N3: β = .753, p_adj_ < .001); peri-ovulatory (N2: β = .630, p_adj_ = .002; N3: β = .707, p_adj_ = .001); and late-luteal (N3: β = .419, p_adj_ = .028). We also found significantly increased relative frontal spindle density during N2 in late-luteal phase compared to menses (β = .498, p_adj_ = .028). Other pairwise comparisons were non-significant (all p_adj_ > .078). Overall, relative frontal spindle density was significantly higher in the luteal phase compared to the follicular phase, with a peak during mid-luteal.

Similarly, there was an overall effect of menstrual phase on central relative spindle density (N2: F(3, 56) = 3.56, p = .019; N3: F(3, 56.2) = 4.51, p = .006), with significantly increased relative spindle density in mid-luteal phase compared to all other phases: menses (N3: β = .625, p_adj_ = .005); peri-ovulatory (N2: β = .564, p_adj_ = .012; N3: β = .495, p_adj_ = .012); and late-luteal (N3: β = .463, p_adj_ = .036)). Other pairwise comparisons were non-significant (all p_adj_ > .412). Relative spindle density were not elevated in the parietal (N2: F(3, 56) = 1.67, p = .184; N3: F(3, 56.1) = 2.33, p = .083) or occipital (N2: F(3, 55.9) = .46, p = .708; N3: F(3, 56.1) = 2.2, p = .097) regions, with all pairwise comparisons across the menstrual cycle non-significant after corrections (all p_adj_ > .090). Thus, we find topographically specific enhancement in sleep spindles in frontal and central scalp electrodes that peak during the mid-luteal phase, when both progesterone and estradiol are high, compared to all other menstrual phases.

Given that frontal and central relative spindle densities showed similar patterns of fluctuation across the menstrual cycle and did not differ significantly from one another (N2: p = .531; N3: p = .316; see Supplemental Materials pg.5), we averaged these regions to improve the reliability and robustness of our relative spindle density measure. Using this fronto-central measure, we again observed a significant overall effect of menstrual phase on relative spindle density (Figure 2B; N2: F(3, 56.1) = 7.28, p < .001; N3: F(3, 56.1) = 9.39, p < .001), with fronto-central relative spindle density significantly increased in mid-luteal phase compared to all other phases (menses: (N2: β = .696, p_adj_ < .001; N3: β = .807, p_adj_ < .001); peri-ovulatory: (N2: β = .671, p_adj_ < .001; N3: β = .738, p_adj_ < .001): late-luteal: (N2: β = .411, p_adj_ = .056; N3: β = .533, p_adj_ = .008)). We employ the fronto-central spindle density measure in all subsequent analyses.

Together, these findings indicate that relative sleep spindle density varies systematically across the menstrual cycle, with pronounced frontal and central increases during the mid-luteal phase. Notably, these changes in relative spindle density occurred in the absence of changes in the proportion of time spent in each sleep stage across the menstrual cycle (see Supplemental Materials Table S1). This pattern aligns with the proposed role of sex hormones in specifically modulating thalamocortical dynamics underlying spindle generation, particularly when progesterone and estradiol are concurrently elevated^56–58^.

### Relation Between Relative Hormonal Levels and Spindle Density Across the Menstrual Cycle

Next, we examined whether hormonal fluctuations across the menstrual cycle are associated with changes in fronto-central relative spindle density (hereafter referred to simply as relative spindle density; see Figure 2C-D and Supplemental Materials Table S4). First, we tested whether the association between estradiol level and relative spindle density differed across menstrual phases by including an estradiol by menstrual phase interaction in the model. This interaction was significant for N3 (F(3, 24) = 4.08, p = .018; Figure 2C) relative spindle density, indicating a differential relation between estradiol and spindle density across menstrual phases. Specifically, higher estradiol during the mid-luteal phase was associated with higher relative spindle density compared to all other phases in follow-up pairwise interaction comparisons (menses: β = .629, p_adj_ = .015; peri-ovulatory: β = .642, p_adj_ = .015; late-luteal: β = -.599, p_adj_ = .026).

No significant interaction was observed for N2 relative spindle density (F(3, 24) = 2.38, p = .094), and no pairwise comparisons survived correction (all p_adj_’s>.084). Significant within-phase correlations showed that estradiol was negatively associated with spindle density during menses in both sleep stages (N2: r = –.413, p_adj_ = .030; N3: r = –.388, p_adj_ = .046), with a similar negative association extending into the peri-ovulatory phase during N3 (r = –.407, p_adj_ = .024).

An overall significant menstrual phase by progesterone interaction for relative spindle density during both N2 (F(3, 18.1) = 4.56, p = .015) and N3 (F(3, 18.1) = 3.63, p = .032) also emerged, indicating a differential relation between progesterone and spindle density across menstrual phases. Higher progesterone levels during mid-luteal compared to menses were associated with increased spindle density in follow-up pairwise interaction comparisons (N2: β = .766, p_adj_ = .024; N3: β = .848, p_adj_ = .024). Within-phase analyses showed a non-significant positive association between progesterone and spindle density during mid-luteal (N2: r = .338, p_adj_ = .108; N3: r = .355, p_adj_ = .084), whereas during menses, progesterone showed a negative association with spindle density (N2: r = –.335, p_adj_ = .053; N3: r = –.325, p_adj_ = .060). Together, these hormone results indicate that having the typical phase-to-hormone expression is associated with increased spindles, whereas having an atypical expression may inhibit thalamocortical spindles.

In the supplemental materials, Figure S2 provides a descriptive illustration of relative spindle density, estradiol, progesterone, and testosterone values across experimental visit days relative to key milestones for each participant’s menstrual cycle, including menses onset and ovulation. This figure is intended to serve as a visual plot of the variability between our variables of interest (with each day containing 1-3 datapoints), not intended for statistical comparisons.

### Menstrual Phase Modulation of Overnight Emotional Memory Trade-off

Having established that (1) the sex hormone dynamics can be accurately captured across the menstrual cycle (Figure 2A), (2) spindles fluctuate across the menstrual cycle (Figure 2B), and (3) hormones differentially relate to relative spindle density in a menstrual phase-dependent manner (Figure 2C-D), we next examined whether and how these dynamics affect behavioral outcomes. Specifically, we tested whether menstrual cycle-related changes in relative spindle density explained overnight processing of emotional memory using the emotional pictures task (see Figure 1B-C). Given that previous work reported that spindles differently affect negative and neutral memories^47,59^, we used an overnight emotional memory trade-off measure (i.e., trade-off score = change in overnight memory for negative minus neutral pictures^60–62^) to examine whether menstrual phase or menstrual-related changes in relative spindle density biased memory towards negative or neutral content.

See Supplemental Materials for analysis of baseline (Test 1) d’ and the overnight change in d’ (Test 2 minus Test 1) for negative and neutral images separately. Briefly, Test 1 d’ for neutral (all p’s>.067) or negative pictures did not vary across menstrual phases (all p’s>.856) images (Table S5) nor did the overnight change in neutral (all p’s>.141) or negative d’ (all p’s>.268) (Table S10; Figure S4). Furthermore, overnight emotional memory trade-off also remained stable across the menstrual cycle (see Figure S3A), with no overall effect of menstrual phase (F(3, 53.1) = .89, p = .452) nor significant pairwise comparisons between phases (p_adj_’s>.557). See Table 1 for the full results of overnight emotional memory trade-off across the menstrual cycle. While the average overnight emotional memory trade-off was stable across menstrual phases, there was substantial inter-individual variability across menstrual phases (Figure S3A). This suggests that although the overall overnight trade-off was unchanged, individuals differed in the relative consolidation of negative versus neutral memories across menstrual phases. Given the substantial hormonal (Figure 2A) and spindle fluctuations (Figure 2B), we next investigated the independent contributions of hormone levels and spindle density to this variability, and whether their associations with the overnight emotional memory trade-off varied across menstrual phases.

**Table 1.** Overnight Emotional Memory Trade-off Across the Menstrual Cycle and Its Associations with Relative NREM Spindle Density. The first panel presents pairwise menstrual phase comparisons in overnight emotional memory trade-off, and the second panel presents associations between relative NREM spindle density and overnight emotional memory trade-off across and within menstrual phases. Across-cycle comparisons are reported as pairwise phase comparisons, whereas within-cycle associations are reported as Pearson correlations within each phase. β = regression coefficient; SE = standard error; CI = confidence interval; EPT = emotional pictures task; MS = menses; PO = peri-ovulatory; ML = mid-luteal; LL = late-luteal. Bold values indicate p_adj_ or p ≤ .05.

|  | **Overnight Emotional Memory Trade-off** |  |  |  |  | **NREM Spindle Density** |  |  |  |  |  |  |  |  |
|  |  |  |  |  |  |  | **Across-Cycle Comparisons** |  |  |  |  | **Within-Cycle Correlations** |  |  |
| **EPT** | **Interaction** | ***β*** | ***SE*** | ***p*** | ***p<sub>adj</sub>*** | **Interaction** | ***β*** | ***SE*** | ***p*** | ***p<sub>adj</sub>*** | **Phase** | ***r*** | ***95% CI*** | ***p*** |
|---|---|---|---|---|---|---|---|---|---|---|---|---|---|---|
| *d’* | PO − MS | .312 | .194 | .113 | .557 | PO − MS | **-.651** | **.175** | **<.001** | **.004** | MS | **.285** | **[.007, .522]** | **.044** |
|  | ML − MS | .044 | .187 | .814 | .814 | ML − MS | **-.637** | **.221** | **.006** | **.020** | PO | **-.301** | **[-.539, -.018]** | **.037** |
|  | LL − MS | .176 | .191 | .359 | .557 | LL − MS | -.258 | .167 | .129 | .155 | ML | -.259 | [-.501, .021] | .069 |
|  | ML − PO | -.269 | .211 | .209 | .557 | ML − PO | .014 | .220 | .947 | .947 | LL | .068 | [-.230, .355] | .654 |
|  | LL − PO | -.136 | .169 | .427 | .557 | LL − PO | .392 | .189 | .045 | .091 |  |  |  |  |
|  | LL − ML | .132 | .179 | .464 | .557 | LL − ML | .378 | .216 | .089 | .134 |  |  |  |  |

### Relation Between Relative Hormonal Levels, Spindle Density, and the Overnight Emotional Memory Trade-off Across the Menstrual Cycle

We investigated whether the relation between relative hormone levels and overnight emotional memory trade-off changed with menstrual phases (see Supplemental Materials Table S7). Neither estradiol (F(3, 23.2) = .935, p = .439) nor progesterone (F(3, 17.5) = .263, p = .851) showed an interaction with overnight emotional memory trade-off across menstrual phase, suggesting that the relation between relative hormone levels and overnight emotional memory trade-off does not differ across menstrual phases. Similarly, all follow-up pairwise interaction comparisons were non-significant for relative estradiol (all p_adj_’s > .408) and relative progesterone (all p_adj_’s = .876).

Next, we investigated whether the relation between relative spindle density and overnight emotional memory trade-off changed with menstrual phases (see Figure 2E and Table 1). To improve statistical sensitivity in the reduced dataset containing emotional pictures task data (see Data Reduction and Cleaning for more information), we combined N2 and N3 into a single relative NREM spindle density measure. Results for menstrual phase by spindle density interactions (across-phase pairwise interaction comparisons) and correlations between spindle density and overnight emotional memory trade-off within each menstrual phase can be found in Table 1. We report relative N2 and N3 spindle density results in Supplemental Materials (see Table S9 and Figure S3D-I).

A significant overall menstrual phase and relative spindle density interaction for overnight emotional memory trade-off (F(3, 36.2) = 5.13, p = .004) was observed, suggesting that the relation between relative spindle density and overnight emotional memory trade-off differed across menstrual phases. Pairwise interaction comparisons showed that menses and peri-ovulatory phases (β = .651, p_adj_ = .004) and menses and mid-luteal phases (β = .637, p_adj_ = .020) differed in the relation between spindles and overnight emotional memory trade-off (Figure 2E).

To understand the direction of these phase-dependent differences, we examined the correlation between relative spindle density and overnight emotional memory trade-off within each menstrual phase. Individuals with relatively larger spindle density showed significantly reduced negative memory bias during peri-ovulatory (r = –.301, p = .037) and marginally reduced negative memory bias during mid-luteal (r = –.259, p = .069). As such, with increased spindles relative to one’s own mean, there was an increase in neutral overnight emotional memory performance compared to negative during these high hormone phase. In contrast, during menses, individuals with relatively larger spindle density showed greater negative memory bias (r = .285 p = .044). See Supplemental Materials for main effects of this interaction model (Table S8) and analysis of negative and neutral memory performance separately (Tables S10-S11, Figure S4).

Together, these findings indicate that the relation between relative spindle density and overnight emotional memory trade-off is modulated by the menstrual cycle. In high hormone phases (peri-ovulatory and mid-luteal), relatively denser spindle activity biases overnight consolidation towards more neutral than negative memories, whereas in low hormone phases relatively denser spindle activity biases consolidation toward more negative memories.

## Discussion

The menstrual cycle is one of the most fundamental yet understudied modulators of brain dynamics. Here, we conducted a repeated-measures, within-subject design tracking hormone levels, sleep brain rhythms, and emotional memory performance longitudinally across four menstrual phases. By combining hormones, polysomnography-derived sleep measures, and emotional memory, we address a major gap linking changes in hormones and sleep across the menstrual cycle to behavioral outcomes. We demonstrate that naturally occurring fluctuations in sex hormones are associated with relative changes in sleep spindles and these fluctuations predict shifts in overnight biases in emotional memory. Accordingly, relative spindle density peaked during the mid-luteal phase (Figure 2B), with higher estradiol and progesterone levels associated with greater relative spindle density than during menses (Figure 2C-D).

However, during menses, when hormones are expected to be low, those with higher relative hormones had lower relative spindle density (Figure 2C-D). Despite extensive fluctuations in hormones and spindles across the menstrual cycle, the average overnight emotional memory trade-off remained stable. However, this overall stability masked substantial within-subject variability. Harnessing data from the same woman across different points in the menstrual cycle, we found that relative spindle density – and not relative hormone levels (Table S7) – predicted the emotional memory trade-off in a menstrual phase-dependent manner (Figure 2E). During the low-hormone menses phase, females with greater relative spindle density showed enhanced memory for negative compared to neutral information, whereas those with lower relative spindle density showed enhanced memory for neutral relative to negative information. Notably, this relation reversed during high hormone peri-ovulatory and mid-luteal phases, such that females with greater relative spindle density instead showed enhanced memory for neutral relative to negative information. That is, whether spindles preferentially consolidate negative or neutral memories overnight is closely linked to hormonal milieu and menstrual phase. More broadly, our findings highlight the importance of accounting for endogenous biological variation when studying brain function and demonstrate that within-subject approaches reveal dynamic neural mechanisms underlying stable overall cognitive outcomes.

The present study advances prior findings of sleep across the menstrual cycle^21–24,63^ by demonstrating that the relation between ovarian sex hormones and sleep spindles is unlikely to be uniformly positive or negative across the menstrual cycle.

Instead, the fluctuations in sleep spindles within an individual depend on ovarian hormone levels at each menstrual phase. More specifically, we observed that higher relative spindle density during mid-luteal compared to other phases was associated with elevated estradiol and progesterone levels, whereas during the peri-ovulatory phase higher relative spindle density was associated with lower estradiol levels. One possibility, therefore, is that the concurrent presence of progesterone may contribute to the association between elevated estradiol and spindle density during the mid-luteal phase. Alternatively, progesterone alone may be sufficient to support spindle generation. The mechanistic basis for progesterone’s spindle-promoting effects may involve its neuroactive metabolite, allopregnanolone. Progesterone is converted in the brain to allopregnanolone, which enhances GABA-A receptor signaling and inhibitory tone in the thalamic reticular nucleus – the pacemaker for spindle generation^56,57^. Through this signaling pathway, progesterone may help to create the optimal conditions for spindle production^57,58^. Indeed, spindle density can be pharmacologically enhanced with zolpidem, a GABA-A agonist, and increase emotional memory consolidation^47,59^. In contrast, the mechanistic basis for estrogens generating spindles remains unknown.

Here, we provide evidence that during the peri-ovulatory phase when estradiol levels are high in the absence of high progesterone, there is lower relative spindle density and prior work in ovariectomized rats has shown that administration of estrogens reduces NREM sleep^64,65^. As such, estrogens may not support spindle generation in the absence of progesterone. Further supporting the importance of hormonal milieu, we also found that during menses, when ovarian hormones are typically lowest, higher concentrations of estradiol and progesterone were associated with reduced relative spindle density.

Taken together, these findings suggest that the association between ovarian hormones and spindle density depends on the broader hormonal milieu, such that the same hormone may have different associations with spindle density depending on the levels of other ovarian hormones present and whether those levels are the typical phase-to-hormone expression.

Hormonal fluctuations across the menstrual cycle may also have broader implications for emotional functioning. Mood has been shown to fluctuate across the menstrual cycle, with the falling and low-hormone phases associated with greater negative affect than the high-hormone phases^35–37^. However, unlike mood, we did not find significant fluctuations across the menstrual cycle in overnight consolidation of negative compared to neutral information. These results are consistent with a recent meta-analysis by Hsu et al. (2021) that found no significant effect of menstrual phase on recall of negative, neutral, or positive stimuli^38^. We advance this literature by demonstrating that although the overall emotional memory trade-off remains stable across the menstrual cycle, the relation between relative sleep spindles and emotional memory differs across menstrual phases. This suggests that while menstrual cycle-related hormonal changes may not alter overnight emotional memory performance itself, hormones may instead impact the sleep physiological mechanisms that support consolidation of emotional memories. One potential explanation that warrants further examination is that sleep preferentially consolidates information that is tagged as salient during encoding, and that salience may be the shifting factor across the menstrual cycle.

Mood can shift salience and bias encoding and retrieval of information^66–70^. Accordingly, in an exploratory analysis we found that self-reported mood on experimental visit days was associated with baseline (Test 1) memory performance. Specifically, during menses, greater levels of anger correlated with negative memory performance, while during peri-ovulatory phase, negative mood was associated with neutral memory performance. Additionally, during menses, we found that overnight negative arousal increased while negative arousal decreased during all other menstrual phases (see Figure S4, Table S10). Together with our primary outcomes, these exploratory findings raise the possibility that daily mood fluctuations influence the salience of information during encoding and consolidation, and that the observed spindle-emotional memory interactions reflect systematic, phase-dependent associations among mood, memory, and sleep across the menstrual cycle. Consistent with this hypothesis, experimentally induced sad mood selectively enhanced recognition of negative (mood-congruent) information without changing overall memory performance^70^. The menstrual cycle may similarly shape emotional salience through its influence on mood across hormonal phases^35–37^. During low hormone menses, women are more vulnerable to negative information such that negative memories are tagged at encoding for preferential consolidation, whereas during high hormone phases, women are more emotionally resilient and therefore tag less negative information for greater consolidation during sleep. Although this interpretation is consistent with our findings and prior work on mood-congruent memory^66–70^, the present study did not set out to directly test whether mood at encoding impacts the relation between menstrual phase, sleep, and emotional memory. Therefore, future studies are needed to thoroughly evaluate this proposed mechanism.

The present findings may have implications for understanding individual differences in vulnerability to affective symptoms. Females are twice as likely as men to develop depression and anxiety during their lifetime, and biological differences, including sex hormones, may contribute to this disparity^71^. Sex hormone fluctuations are associated with affective symptoms in premenstrual syndrome (PMS) and premenstrual dysphoric disorder (PMDD), which affect an estimated 3-8% of females, and are characterized by mood symptoms that may impair daily functioning and co-occur with sleep disturbances^72,73^. Symptoms of PMS and PMDD typically emerge during the late luteal phase, when ovarian hormone levels decline, and may persist into menses, when hormone levels are low. In the present study, we identified menses as a phase in which greater relative sleep spindle density was associated with enhanced consolidation of negative relative to neutral information, whereas this association reversed during higher-hormone phases. Additionally, within menses phase, mood guided memory towards more negative content. These findings raise the possibility that swings in mood shift the priority of spindle-dependent memory consolidation under different hormonal conditions. In individuals with heightened sensitivity to hormonal fluctuations, such mechanisms may increase vulnerability to negative affect. Our approach, therefore, provides a framework for future studies investigating whether altered interactions among ovarian hormones, sleep spindles, and emotional memory contribute to affective symptoms in females, particularly those with PMS, PMDD, and other menstrual cycle-related mood disturbances. If these mechanisms contribute to symptom vulnerability, sleep-dependent emotional processing may represent a potential target for interventions aimed at alleviating affective symptoms.

Several limitations of the current study should be noted. First, hormone measurements were not available for all participants, which reduced sample sizes for analyses involving hormones. Second, we relied on salivary hormone assays, which reflect free hormone levels but differ from measurements obtained via blood or other methods^74^. Third, our sample included only healthy females, limiting the generalizability of these findings to populations with hormonal dysregulation or clinical conditions.

Fourth, participants were not using oral contraceptives, so it remains unclear how synthetic sex hormones may influence spindle density or memory processes compared to endogenous sex hormones. Fifth, the emotional pictures task included only negative and neutral stimuli, leaving open the question of whether these findings would generalize to positive emotional memories. Sixth, we only assessed memory overnight and did not include longer retention intervals as in some prior studies^12,13,26^, limiting direct comparisons with those findings. Future studies should follow the same women over longer longitudinal timeframes to assess the reproducibility of these findings and determine how the associations among hormonal fluctuations, sleep, and memory may change with age and other individual factors.

In conclusion, our findings demonstrate that the neural mechanisms supporting sleep-dependent emotional memory consolidation vary across the menstrual cycle.

Although the overall overnight emotional memory trade-off remained remarkably stable across menstrual phases, we documented a reversal in the association between relative spindle density and the overnight emotional memory trade-off across menstrual phases. This reversal suggests that spindle-dependent consolidation is not static, but instead flexibly prioritizes different emotional information depending on the hormonal milieu and its associated affective state. Together, these results suggest that sex hormones may be an endogenous regulator of thalamocortical sleep dynamics and that the brain’s endocrine environment may continuously shape the influence of sleep on emotional memory. Understanding the underlying neural mechanisms is crucial for identifying why these processes are impaired in some females, which may have important implications for individuals with premenstrual syndrome, premenstrual dysphoric disorder, and other menstrual-related mood disturbances. More broadly, by leveraging the menstrual cycle as a natural within-subject experiment, this study provides a mechanistic framework linking endogenous hormonal fluctuations to sleep physiology and emotional memory consolidation. Future work is well positioned to use these findings as a framework for understanding affective vulnerability across the menstrual cycle and suggest new opportunities for sleep interventions that account for menstrual phase to promote emotional health.

## Methods

### Participants

Sixty-nine healthy female adults between the ages of 18 and 35 (*M*_age_ = 24.2 years, SD = 4.40) provided informed consent, which was approved by the Institutional Review Boards at the University of California, Irvine and SRI international (reference number #20184652) and conducted in accordance with the Declaration of Helsinki. All participants were healthy with no personal history of neurological, psychological, sleep disorders, or other chronic illnesses. Our exclusion criteria, assessed through self-report, included irregular sleep/wake cycles, irregular menstrual cycles, having a delayed circadian phase (defined as having a habitual bedtime after 02:00 am and a habitual wake time after 10:00 am), past history or present diagnosis of a sleep disorder, personal or familial history of diagnosed psychopathology, substance abuse/dependence, loss of consciousness greater than two minutes, a history of epilepsy, current use of psychotropic medications, current use of oral contraceptive medications or hormonal therapy, non-correctable visual impairments, or any cardiac or respiratory illness that might affect cerebral metabolism. Participants were also excluded if they exceeded cutoff thresholds on screening questionnaires, including Epworth Sleepiness Scale scores > 12, Horne–Östberg scores outside the 2–6 range, Generalized Anxiety Disorder-7 scores ≥ 10, or Beck Depression Inventory-II scores ≥ 20. Participants were compensated monetarily for their participation. See Supplemental Materials S1 for participant demographic characteristics.

### Procedure

All participants first completed a pre-screening questionnaire to determine initial eligibility. Those who qualified then attended an orientation with a trained member of the research staff to review the eligibility criteria, study details, and have the participants sign the informed consent form. Following consent, all participants completed baseline questionnaires assessing full eligibility and collecting demographic information (see Supplemental Materials Table S1 for demographic characteristics).

Participants then completed the baseline phase of the experiment, which included at least one menstrual cycle. During this baseline phase, participants wore an Oura ring© (Gen 2, firmware 2.43.1; Ōura Health Oy, Oulu, Finland) and completed diaries twice a day, once in the morning and once in the evening. On the diary, participants also recorded days of active menstrual bleeding, whether they completed a commercial urine ovulation test (PREGMATE®, Ovulation Midstream Test Predictor Kit; sensitivity level: 25 mlU/mL), and if applicable, the result and a photo of the ovulation test. Due to variability in the follicular phase^5,75^, participants began daily ovulation testing using their first urine of the day starting five days before their estimated ovulation date and continued for three days after their first positive result or longer if the test results were ambiguous. The estimated ovulation date was calculated based on participant-reported prior menstrual dates and cycle length, typically occurring approximately 14 days before the expected start of the next cycle (e.g., day 14 in a 28-day cycle). Trained members of the study staff confirmed positive ovulation results and determined if participants should continue daily testing. Participants who missed more than one test within this peri-ovulatory window were considered non-adherent to the protocol, and their experimental visit was pushed to their next menstrual cycle.

### Experimental Visits and Menstrual Cycle Classification

After the baseline phase, participants underwent five in-laboratory visits. First, participants completed an adaptation visit during which they learned the task instructions for the experimental nights and slept in-lab with electroencephalography and a nasal cannula to screen for sleep apnea and minimize the “first night effect” during the subsequent experimental visits^76^. Then, participants completed four experimental visits corresponding to four phases of the menstrual cycle (see Figure 1A): menses, peri-ovulatory, mid-luteal, and late-luteal. The order of experimental visits was counterbalanced across participants. At each experimental visit, salivary sex hormone levels were measured (see Saliva samples for sex hormone assessment section or this study’s protocol paper^77^ for more information).

In healthy young females, the menstrual cycle typically spans ∼28 days and is characterized by dynamic fluctuations in sex hormones, including estradiol and progesterone (see Figure 1A). The menstrual cycle begins with the follicular phase (approximately days 1–14), starting with menses, which is defined by active menstrual bleeding and low levels of estradiol and progesterone^4^; accordingly, the menses visit was completed during active menstrual bleeding. This is followed by the peri-ovulatory period, during which estradiol rises sharply and peaks shortly before ovulation; the peri-ovulatory visit was scheduled two days before the expected day of a positive ovulation test (confirmed by a PREGMATE® commercial urine assay), yet after the study was completed we expanded this window to include five days before to three days after a confirmed positive ovulation test (more information^77^). The luteal phase follows ovulation and includes a mid-luteal period characterized by elevated progesterone and estradiol. The mid-luteal visit occurred approximately five to nine days following a confirmed positive ovulation test. The late-luteal period describes the last few days of the luteal phase, during which both hormones decline in preparation for the next menses, as such, the late-luteal visit occurred approximately ten to fourteen days following a confirmed positive ovulation ^4^. Supplemental Materials Figure S2 illustrates the actual timing of experimental visit days in relation to a confirmed positive ovulation and menses and the values of relative spindle density, estradiol, progesterone, and testosterone in reference to these key menstrual cycle milestones. For visits that occurred outside the expected window for a given menstrual phase, or for which a confirming event (e.g., positive ovulation test) was not available, the study team reviewed the case and determined the appropriate handling. For a detailed description of how such visits were managed, see Supplemental Materials pg. 2-3 or our protocol paper^77^.

For each experimental visit, participants reported to the lab approximately three hours before their bedtime and completed the encoding phase and initial test of the Emotional Pictures Task (see Emotional Pictures Task section for more details), along with other cognitive tasks (see protocol paper^77^ for more details on other tasks and counterbalancing). After the evening portion of cognitive testing, polysomnography was administered (see Polysomnography section for more details), and participants went to sleep in the lab around their usual bedtime. Participants were given at least 7 hours of sleep opportunity and were woken around their usual wake time, but no later than 9:00 AM. They were then provided with breakfast and a break. At least thirty minutes after awakening, participants completed the morning portion of the cognitive testing, which included the second test of the emotional pictures task. Participants completed this protocol four times, once for each phase of the menstrual cycle (see Figure 1B-C for emotional pictures task schematic and experimental visit timeline). Again, visit order was counterbalanced across participants.

### Polysomnography

This study used a 32-channel electroencephalography (EEG) cap (EASYCAP GmbH) with Ag/AgCl electrodes placed according to the international 10–20 System^78^. There were 22 neural channels, 2 electrocardiogram (ECG), 2 submental electromyogram (EMG), 2 electrooculogram (EOG), a ground, a reference channel, and 2 mastoid recordings. At the University of California, Irvine site, EEG was recorded at a 5000-Hz sampling rate and preprocessed in BrainVision Analyzer 2.0 (BrainProducts, Munich Germany). At SRI International, EEG was recorded at a 256-Hz sampling rate and preprocessed in Compumedics (Compumedics Neuroscan, North Carolina, USA). During preprocessing, all neural electrodes were re-referenced to the contralateral mastoid, with midline channels (FPz, Fz, Cz, CPz, Pz, POz) re-referenced to the mean of both mastoids, and artifacts and arousals were removed via visual inspection. All neural and EOG channels were band-pass filtered in MATLAB using zero-phase finite impulse response (FIR) filters from 0.3-35 Hz. In addition to EEG, respiratory effort signals from abdominal and chest sensors were collected. UCI EEG files were then down-sampled to 256-Hz to match the sampling rate of the SRI files. The raw data were scored using eight neural electrodes (F3, F4, C3, C4, P3, P4, O1, O2), EMG, and EOG according to American Academy of Sleep Medicine guidelines for sleep staging in 30-s epochs^79^. Sleep was categorized into non–rapid eye movement (NREM) and rapid eye movement (REM) stages. NREM sleep includes three substages: NREM Stage 1 (N1); NREM Stage 2 (N2), defined by the presence of sleep spindles (12–15 Hz) and K-complexes; and NREM Stage 3 (N3), also known as slow wave sleep, characterized by high-amplitude delta activity (0–4 Hz) ^79^. REM sleep is characterized by low-amplitude mixed-frequency EEG activity, rapid eye movements, and reduced muscle tone (atonia)^79^. After scoring, we calculated percent of total sleep time (TST) in each sleep stage (NREM Stage 1, NREM Stage 2 (N2), NREM Stage 3 (N3), and REM). There were no changes in sleep architecture across the menstrual cycle (see Supplemental Materials Table S1).

### Spindle Detection Algorithm

Spindle detection was performed separately for each EEG channel using a Hilbert-transform-based burst detection algorithm adapted from methods developed by Malerba et al. ^80^. Detection was restricted to artifact-free segments of sleep stage NREM stages (N2 and N3). EEG data were band-pass filtered between 12 and 15 Hz using a sixth-order Butterworth filter with zero-phase distortion. The root mean square amplitude was computed over 100ms epochs, and the resulting 30-second segments were z-scored. Peaks exceeding 3.5 standard deviations from the mean, with a minimum prominence of 0.5 standard deviations, were identified as candidate spindle events. For each detected putative event, a 2-second time window (−1 to +1 s around the spindle peak) was extracted from the original signal. The data were then high pass filtered at 0.006 Hz to remove ultra-slow drifts before computing the Morlet Wavelet transform. Time-frequency analysis was then applied to determine spindle peak time, start and end times, and dominant frequency. This approach follows established spindle detection methodologies (e.g., ^25,81^) by first filtering in the sigma band to identify candidate events, followed by time-frequency verification to ensure spindle rhythmicity and spectral consistency.

The method ensures that detected spindles are isolated, persistent oscillatory events rather than artifacts from neighboring frequency bands or transient noise. We detected sleep spindles within the 12-15 Hz frequency band. Spindle density for each electrode was calculated as the total number of detected spindles in NREM N2 and N3 across the night, divided by the total time (in minutes) spent in that sleep stage. We analyzed spindle density within individual regions: frontal (FP1, FPz, FP2, Fz, F3, F4, F7, F8), central (C3, T7, Cz, CPz, C4, T8), parietal (P7, P3, Pz, P4, P8), occipital (O1, POz, O2), and fronto-central (FP1, FPz, FP2, Fz, F3, F4, F7, F8, C3, T7, Cz, CPz, C4, T8). After spindle density was calculated, we z-scored the data within each subject and across visits to get our measure of relative spindle density (see Statistical Analysis Framework section for more information).

### Emotional picture task

#### Stimuli

The emotional pictures task consisted of three phases: an encoding phase and two testing phases, see Figure 1B-C. The pre-sleep testing phase was in the evening, immediately following encoding (Test 1), and the post-sleep testing phase was the next morning after a night of sleep in the lab and approximately 12 h after encoding (Test 2). Participants were shown and asked to remember negative and neutral pictures from the International Affective Picture System, or IAPS^82^. The standard IAPS ratings range from 1 to 9 for both valence and arousal. For valence, 1 indicates not negative and 9 highly negative images, and for arousal, 1 indicates low arousal and 9 high arousal. These ratings were used to select neutral, low-arousing images and negative, highly arousing images to be used in the study. After each stimulus was presented during encoding and testing, participants were asked to rate the valence of the stimulus and their physiological arousal to the stimulus on the 1-9 scale. The negative and neutral pictures were counterbalanced across visits without repetition. This task was administered on a Windows computer using MATLAB with Psychtoolbox.

### Encoding and testing procedure

To control for primacy and recency effects, we presented four neutral pictures both before and after the stimulus set; these were not included in the analyses. During the encoding phase, participants viewed 20 negative and 20 neutral pictures, each for 500 ms. A fixation marker was presented for 1,000 ms prior to each picture. In the testing phase, the encoded images were divided across two tests: in Test 1, participants were shown half of the previously presented pictures along with 20 new pictures (10 negative and 10 neutral), and in Test 2, participants were shown the remaining half of the previously presented pictures along with a second set of new pictures. Participants had unlimited time to determine whether each image was “old” (shown at encoding) or “new.” See Figure 1B-C for emotional pictures task timeline and example.

### Performance measures

First, we quantified the overnight change in d′ from Test 1 to Test 2 (Test 2 – Test 1) for negative and neutral images, where d′ (z-transformed hit rate minus z-transformed false alarm rate) measures discrimination of old from new items independent of response bias. Our primary measure was the overnight emotional memory trade-off which was calculated as the difference between negative and neutral overnight d′ change (e.g., negative overnight d′ change minus neutral), capturing whether sleep differentially processed negative versus neutral information. Overnight emotional memory trade-off was cleaned (see Data Reduction and Cleaning for more information) and then z-scored within each female across her visits (see Statistical Analysis Framework). Therefore, values greater than zero reflect timepoints where her memory for negative images (and away from neutral) was higher than her personal average, and values below zero indicate timepoints where her memory for neutral images (and away from negative) was higher. Analyses of hit rate and false alarm rate, as well as separate analyses of negative and neutral d′, are reported in the Supplemental Materials (see Tables S6, S9-S11, and Figures S3-S4).

### Saliva samples for sex hormone assessment

Saliva was collected by research staff at each experimental session approximately thirty minutes after awakening, prior to brushing teeth, eating, or drinking. Samples were collected by passive drooling into a plastic tube using the Salimetrics SalivaBio Passive Drool Collection Kit and stored at −20°C until shipment to the Institute for Interdisciplinary Salivary Bioscience Research for analysis. Samples were thawed to room temperature, mixed by inversion and vortexing, and centrifuged at 3500 revolutions per minute for 15 minutes to separate the supernatant from mucin and debris. The resulting supernatant was analyzed in duplicate using commercially available enzyme-linked immunosorbent assay (ELISA) kits from Salimetrics, following the manufacturer’s protocol, to determine concentrations of 17β-estradiol (E2), progesterone, and testosterone. The assay detection ranges were 0.1–32 pg/mL for estradiol, 5–2,430 pg/mL for progesterone, and 1–600 pg/mL for testosterone. Inter-assay coefficients of variation were 1.47% for estradiol, 5.24% for progesterone, and 12.01% for testosterone. Assay controls were evaluated according to the manufacturer’s acceptance criteria. See protocol paper^77^ for more details on salivary hormone analysis.

### Data Reduction and Cleaning

The initial dataset included 69 participants. Participants with only a single visit were excluded, since within-subject z-scores cannot be calculated from a single data point (see Statistical Analysis Framework); this removed seven participants who withdrew after their first visit (n = 62). Two participants withdrew after their second visit and two after their third visit. Consequently, 62 participants completed ≥ two visits, 60 completed ≥ three visits, and 58 completed all four visits. One participant with all four visits had unusable EEG data. Therefore, for spindle analyses, the dataset included 61 participants: 61 with ≥ two visits, 59 with ≥ three visits, and 57 with four visits. For analyses utilizing salivary hormone data, the dataset was further reduced because only 46 participants had salivary hormone data (46 with ≥ two visits, 42 with ≥ three visits, and 36 with all four visits).

Data were further reduced due to emotional pictures task collection errors or participants choosing to skip the task, often due to the high emotional content of the task. Among participants with four visits, six had one unusable session (three usable visits), two declined the task after the second visit (two usable visits), and three had three unusable sessions due to missing data or task denial (one usable visit). One participant with two visits refused the task after the first session (one usable visit), and another participant with two visits did not complete any emotional pictures task sessions (no usable visits). Participants with only one usable visit of emotional pictures task data were excluded, again, as z-scores cannot be computed from a single session. After these exclusions, the emotional pictures task dataset included 57 participants: 57 with ≥ two visits, 55 with ≥ three visits, and 47 with four visits. The analyses examining spindles in relation to overnight emotional memory trade-off included 56 participants: 56 with ≥ two visits, 54 with ≥ three, and 45 with four.

### Statistics

#### Statistical Analysis Framework

Our analysis followed a consistent statistical approach. Linear models were fit using the base stats package in R and all data included in the models were within-subject z-transformed across all visits for which data was available. We first assessed overall main effects (outcome ∼ menstrual phase) and interactions (outcome ∼ menstrual phase * predictor) using robust Wald F-tests with the Hotelling–T² small-sample correction (implemented using the clubSandwich package in R)^83^. This approach can provide accurate inference in repeated measures designs with limited cluster sizes by testing whether all main effect or interaction terms jointly differ from zero. Pairwise comparisons between menstrual phases were then examined to identify which specific phase transitions showed differential relations. For these comparisons, we used Satterthwaite-adjusted degrees of freedom and cluster-robust variance estimators with participant ID as the clustering variable to account for repeated measures in a linear model. In interaction models, regression coefficients (β) test whether predictor-outcome slopes differ across menstrual phases (e.g., whether the association between hormone level and relative spindle density changes across menstrual phases), indicating whether within-subject associations vary as a function of menstrual phase. For models that included hormone level as a predictor, we separately assessed each hormone. To control for the increased risk of Type I error due to multiple comparisons, we applied the Benjamini-Hochberg procedure to adjust p-values^84^. See individual sections for more information on how these models were adjusted.

For all measures, we utilized within-subject z-scored data to isolate within-subject dynamics while reducing the influence of between-subject differences. Specifically, each participant’s data were standardized to their own mean and standard deviation, allowing analyses to capture relative changes across menstrual phases rather than differences in values between individuals. This normalization approach preserves the temporal pattern of each participant’s fluctuations while placing all measures on a common within-subject scale. Due to the normalization, we did not use linear mixed-effects models with participant ID as a random effect term. Instead, as mentioned before, we addressed the non-independence of observations by using cluster-robust variance estimators.

Additionally, because all predictors and outcomes were within-subject z-transformed prior to analysis, β coefficients represent standardized within-person effect sizes, indexing the expected change in the outcome (in standard deviation units) associated with a one standard deviation change in the predictor. Thus, β coefficients can be interpreted as effect sizes reflecting the magnitude of within-subject associations, with larger β values indicating stronger within-subject effects.

### Confirmation of Menstrual Phase by Sex Hormone Profiles

Before testing our primary aims, we verified accurate menstrual phase categorization by confirming that expected hormonal fluctuations were present across visits. For these models, our outcome variables were hormone level (estradiol, progesterone, or testosterone – analyzed separately) with predictor variable as menstrual phase (i.e. lm(hormone ∼ menstrual phase)). We adjusted p-values for the six pairwise comparisons between menstrual phases, thus controlling the false discovery rate, and only results where the adjusted p-value (p_adj_) was below 0.05 were considered significant and reported.

### Menstrual Phase Modulation of Relative Spindle Density

After confirming the expected hormonal fluctuations were present, we tested whether relative spindle density varied across menstrual phases using the same statistical framework as defined above (i.e., lm(relative spindle density ∼ menstrual phase); see Statistical Analysis Framework for more details). Again, we adjusted p-values for the six pairwise comparisons between menstrual phases and reported values that are below threshold (p_adj_< 0.05). For similar analysis on sigma power, see Supplementary Materials (see Table S12 and Figure S5).

### Relation Between Relative Hormonal Levels and Spindle Density Across the Menstrual Cycle

To examine how hormonal influences on relative spindle density change across the menstrual cycle, we tested the overall interaction between menstrual phase and hormone level on fronto-central relative spindle density, then examined the six pairwise comparisons across all menstrual phases (i.e. lm(relative spindle density ∼ menstrual phase * hormone level)). Again, we adjusted for six pairwise comparisons using the Benjamini-Hochberg procedure to control the false discovery rate (p_adj_< 0.05). See Menstrual Phase Modulation of Relative Spindle Density results section for explanation of why we combined the frontal and central regions for subsequent analyses.

Then, to further explain the dynamics across the menstrual cycle, we investigated whether individual variability in hormone level predicted relative spindle density during each menstrual phase. Within each phase, we computed Pearson correlations between z-scored hormone level (estradiol or progesterone) and fronto-central relative spindle density. To account for multiple comparisons across the two hormone tests, the two corresponding p-values were adjusted using the Benjamini-Hochberg procedure to control for the false discovery rate (p_adj_< 0.05).

### Menstrual Phase Modulation of Overnight Emotional Memory Trade-off

Here, we examined how overnight emotional memory trade-off varied across the menstrual cycle (i.e. lm(overnight emotional memory trade-off ∼ menstrual phase)).

Specifically, we tested for an overall effect of menstrual phase on the within-subject z-scored overnight emotional memory trade-off (d’). We then examined the six pairwise comparisons between phases. Again, we adjusted p-values for the six pairwise comparisons between menstrual phases and reported values that are below threshold (p_adj_< 0.05). Potential confounding factors, including depressive symptoms, sleep hygiene, perceived stress, and emotion regulation difficulties, were evaluated, but their inclusion did not significantly improve model fit (see Supplemental Materials, pg.5).

Additionally, we assessed baseline differences in emotional memory across the menstrual cycle using the Test 1 score and we did not find significant differences (all p’s > .067; Table S5).

### Relation Between Relative Hormonal Levels, Spindle Density, and the Overnight Emotional Memory Trade-off Across the Menstrual Cycle

We investigated whether relative hormone levels and spindle density predicted overnight emotional memory trade-off across the menstrual cycle. We examined pairwise comparisons between menstrual phases for relative spindle density and hormone levels separately (e.g., lm(overnight emotional memory trade-off ∼ menstrual phase * relative spindle density or relative hormone levels)). For these analyses, we averaged N2 and N3 fronto-central spindle density to create a composite measure of NREM spindle density, and then z-scored NREM spindle density to use in this model. Pairwise comparisons between phases were examined with clustering by participant to account for repeated measures, and p-values were adjusted for the six pairwise comparisons and p-values below threshold were considered significant (p_adj_< 0.05).

Similar to Relation Between Relative Hormonal Levels and Spindle Density Across the Menstrual Cycle, within-phase Pearson correlations were conducted between z-scored spindle density, hormone levels, and overnight emotional memory trade-off as follow-up analyses to aid interpretation of the interaction between menstrual phase and spindles or hormones. Because these analyses did not involve direct comparisons between phases and were performed as follow-up tests to interpret the interaction, p-values were not adjusted for multiple comparisons.

## Acknowledgements

This study was supported by the National Institutes of Health (NIH) grant RF1AG061355 (Baker/Mednick).

## Clinical Trial Number

not applicable.

## References

1. Baudry, M., Bi, X. & Aguirre, C. Progesterone-estrogen interactions in synaptic plasticity and neuroprotection. Neuroscience 239, 280–294 (2013).

2. Brinton, R. D. et al. Progesterone Receptors: Form and Function in Brain. Front. Neuroendocrinol. 29, 313–339 (2008).

3. Wharton, W., Gleason, C. E., Olson, S. R. M. S., Carlsson, C. M. & Asthana, S. Neurobiological Underpinnings of the Estrogen – Mood Relationship. Curr. Psychiatry Rev. 8, 247–256 (2012).

4. Hawkins, S. M. & Matzuk, M. M. The menstrual cycle: basic biology. Ann. N. Y. Acad. Sci. 1135, 10–18 (2008).

5. Fehring, R. J., Schneider, M. & Raviele, K. Variability in the Phases of the Menstrual Cycle. J. Obstet. Gynecol. Neonatal Nurs. 35, 376–384 (2006).

6. LaBar, K. S. & Cabeza, R. Cognitive neuroscience of emotional memory. Nat. Rev. Neurosci. 7, 54–64 (2006).

7. Juraska, J. M., Sisk, C. L. & DonCarlos, L. L. Sexual differentiation of the adolescent rodent brain: Hormonal influences and developmental mechanisms. Horm. Behav. 64, 203–210 (2013).

8. Hara, Y., Waters, E. M., McEwen, B. S. & Morrison, J. H. Estrogen Effects on Cognitive and Synaptic Health Over the Lifecourse. Physiol. Rev. 95, 785–807 (2015).

9. Haraguchi, S. et al. Estradiol Promotes Purkinje Dendritic Growth, Spinogenesis, and Synaptogenesis During Neonatal Life by Inducing the Expression of BDNF. The Cerebellum 11, 416–417 (2012).

10. Tsutsui, K. Progesterone Biosynthesis and Action in the Developing Neuron. Endocrinology 149, 2757–2761 (2008).

11. Luine, V. N. Estradiol and cognitive function: Past, present and future. Horm. Behav. 66, 602–618 (2014).

12. Ertman, N., Andreano, J. M. & Cahill, L. Progesterone at encoding predicts subsequent emotional memory. Learn. Mem. 18, 759–763 (2011).

13. Pompili, A., Arnone, B., D’Amico, M., Federico, P. & Gasbarri, A. Evidence of estrogen modulation on memory processes for emotional content in healthy young women. Psychoneuroendocrinology 65, 94–101 (2016).

14. Rasch, B. & Born, J. About Sleep’s Role in Memory. Physiol. Rev. 93, 681–766 (2013).

15. Stickgold, R. & Walker, M. P. Memory consolidation and reconsolidation: what is the role of sleep? Trends Neurosci. 28, 408–415 (2005).

16. Payne, J. D. & Kensinger, E. A. Sleep’s Role in the Consolidation of Emotional Episodic Memories. Curr. Dir. Psychol. Sci. 19, 290–295 (2010).

17. Wood, C., Larsen, L. & Williams, R. Menstrual Characteristics of 2,343 Women Attending the Shepherd Foundation. Aust. N. Z. J. Obstet. Gynaecol. 19, 107–110 (1979).

18. Alzueta, E. & Baker, F. C. The Menstrual Cycle and Sleep. Sleep Med. Clin. 18, 399–413 (2023).

19. Ferrell, R. J. et al. Monitoring reproductive aging in a 5-year prospective study: aggregate and individual changes in steroid hormones and menstrual cycle lengths with age. Menopause 12, 567–577 (2005).

20. Gann, P. H., Giovanazzi, S., Van Horn, L., Branning, A. & Chatterton, R. T., Jr. Saliva as a Medium for Investigating Intra- and Interindividual Differences in Sex Hormone Levels in Premenopausal Women. Cancer Epidemiol. Biomarkers Prev. 10, 59–64 (2001).

21. Driver, H. S., Dijk, D. J., Werth, E., Biedermann, K. & Borbély, A. A. Sleep and the sleep electroencephalogram across the menstrual cycle in young healthy women. J. Clin. Endocrinol. Metab. 81, 728–735 (1996).

22. Ishizuka, Y. et al. Sleep spindle frequency changes during the menstrual cycle. J. Sleep Res. 3, 26–29 (1994).

23. Plamberger, C. P. et al. Impact of menstrual cycle phase and oral contraceptives on sleep and overnight memory consolidation. J. Sleep Res. 30, e13239 (2021).

24. Genzel, L. et al. Sex and modulatory menstrual cycle effects on sleep related memory consolidation. Psychoneuroendocrinology 37, 987–998 (2012).

25. Sattari, N. et al. The effect of sex and menstrual phase on memory formation during a nap. Neurobiol. Learn. Mem. 145, 119–128 (2017).

26. Bayer, J., Schultz, H., Gamer, M. & Sommer, T. Menstrual-cycle dependent fluctuations in ovarian hormones affect emotional memory. Neurobiol. Learn. Mem. 110, 55–63 (2014).

27. Simon, K. C. & Duggan, K. A. To advance sleep science, let’s study change. Sleep 49, zsaf155 (2026).

28. Barth, C. et al. In-vivo Dynamics of the Human Hippocampus across the Menstrual Cycle. Sci. Rep. 6, 32833 (2016).

29. Heller, C. et al. Hormonal milieu influences whole-brain structural dynamics across the menstrual cycle using dense sampling in multiple individuals. Nat. Neurosci. 28, 2588–2600 (2025).

30. Mueller, J. M. et al. Dynamic community detection reveals transient reorganization of functional brain networks across a female menstrual cycle. Netw. Neurosci. 5, 125– 144 (2021).

31. Pritschet, L. et al. Functional reorganization of brain networks across the human menstrual cycle. NeuroImage 220, 117091 (2020).

32. Pritschet, L., Taylor, C. M., Santander, T. & Jacobs, E. G. Applying dense-sampling methods to reveal dynamic endocrine modulation of the nervous system. Curr. Opin. Behav. Sci. 40, 72–78 (2021).

33. Greenwell, S. et al. High-amplitude network co-fluctuations linked to variation in hormone concentrations over the menstrual cycle. Netw. Neurosci. 7, 1181–1205 (2023).

34. Jacobs, E. G. et al. Reorganization of Functional Networks in Verbal Working Memory Circuitry in Early Midlife: The Impact of Sex and Menopausal Status. Cereb. Cortex 27, 2857–2870 (2017).

35. Romans, S., Clarkson, R., Einstein, G., Petrovic, M. & Stewart, D. Mood and the Menstrual Cycle: A Review of Prospective Data Studies. Gend. Med. 9, 361–384 (2012).

36. Handy, A. B., Greenfield, S. F., Yonkers, K. A. & Payne, L. A. Psychiatric Symptoms Across the Menstrual Cycle in Adult Women: A Comprehensive Review. Harv. Rev. Psychiatry 30, 100–117 (2022).

37. Uzoigwe, P. et al. Sleep-dependent mood change is modulated by the menstrual cycle. *Rev*. SLEEP (2026).

38. Hsu, C.-M. K., Ney, L. J., Honan, C. & Felmingham, K. L. Gonadal steroid hormones and emotional memory consolidation: A systematic review and meta-analysis. Neurosci. Biobehav. Rev. 130, 529–542 (2021).

39. Denis, D., Sanders, K. E. G., Kensinger, E. A. & Payne, J. D. Sleep preferentially consolidates negative aspects of human memory: Well-powered evidence from two large online experiments. Proc. Natl. Acad. Sci. 119, e2202657119 (2022).

40. Payne, J. D., Stickgold, R., Swanberg, K. & Kensinger, E. A. Sleep Preferentially Enhances Memory for Emotional Components of Scenes. Psychol. Sci. 19, 781–788 (2008).

41. Payne, J. D. et al. Napping and the Selective Consolidation of Negative Aspects of Scenes. Emot. Wash. DC 15, 176–186 (2015).

42. Anderson, M. C. & Hanslmayr, S. Neural mechanisms of motivated forgetting. Trends Cogn. Sci. 18, 279–292 (2014).

43. Engen, H. G. & Anderson, M. C. Memory Control: A Fundamental Mechanism of Emotion Regulation. Trends Cogn. Sci. 22, 982–995 (2018).

44. Klinzing, J. G., Niethard, N. & Born, J. Mechanisms of systems memory consolidation during sleep. Nat. Neurosci. 22, 1598–1610 (2019).

45. Staresina, B. P., Niediek, J., Borger, V., Surges, R. & Mormann, F. How coupled slow oscillations, spindles and ripples coordinate neuronal processing and communication during human sleep. Nat. Neurosci. 26, 1429–1437 (2023).

46. Cairney, S. A., Durrant, S. J., Jackson, R. & Lewis, P. A. Sleep spindles provide indirect support to the consolidation of emotional encoding contexts. Neuropsychologia 63, 285–292 (2014).

47. Kaestner, E. J., Wixted, J. T. & Mednick, S. C. Pharmacologically increasing sleep spindles enhances recognition for negative and high-arousal memories. J. Cogn. Neurosci. 25, 1597–1610 (2013).

48. Cellini, N., Torre, J., Stegagno, L. & Sarlo, M. Sleep before and after learning promotes the consolidation of both neutral and emotional information regardless of REM presence. Neurobiol. Learn. Mem. 133, 136–144 (2016).

49. Mednick, S. C. et al. The Critical Role of Sleep Spindles in Hippocampal-Dependent Memory: A Pharmacology Study. J. Neurosci. 33, 4494–4504 (2013).

50. Ladenbauer, J. et al. Brain stimulation during an afternoon nap boosts slow oscillatory activity and memory consolidation in older adults. NeuroImage 142, 311– 323 (2016).

51. Latchoumane, C.-F. V., Ngo, H.-V. V., Born, J. & Shin, H.-S. Thalamic Spindles Promote Memory Formation during Sleep through Triple Phase-Locking of Cortical, Thalamic, and Hippocampal Rhythms. Neuron 95, 424–435.e6 (2017).

52. Leach, S. et al. Acoustically evoked K-complexes together with sleep spindles boost verbal declarative memory consolidation in healthy adults. Sci. Rep. 14, 19184 (2024).

53. Mednick, S. C., Cai, D. J., Shuman, T., Anagnostaras, S. & Wixted, J. T. An opportunistic theory of cellular and systems consolidation. Trends Neurosci. 34, 504–514 (2011).

54. Marshall, L. & Born, J. The contribution of sleep to hippocampus-dependent memory consolidation. Trends Cogn. Sci. 11, 442–450 (2007).

55. Bloch, M., Schmidt, P. J., Su, T.-P., Tobin, M. B. & Rubinow, D. R. Pituitary–adrenal hormones and testosterone across the menstrual cycle in women with premenstrual syndrome and controls. Biol. Psychiatry 43, 897–903 (1998).

56. Bäckström, T. et al. Allopregnanolone and mood disorders. Prog. Neurobiol. 113, 88–94 (2014).

57. Clawson, B. C., Durkin, J. & Aton, S. J. Form and Function of Sleep Spindles across the Lifespan. Neural Plast. 2016, 6936381 (2016).

58. Cherpak, C. & Van Lare, S. Menstrual Cycle Fluctuations of Progesterone and the Effect on Sleep Regulation. J. Restor. Med. 9, (2019).

59. Simon, K. C., Whitehurst, L. N., Zhang, J. & Mednick, S. C. Zolpidem Maintains Memories for Negative Emotions Across a Night of Sleep. Affect. Sci. 3, 389–399 (2022).

60. Waring, J. D., Payne, J. D., Schacter, D. L. & Kensinger, E. A. Impact of individual differences upon emotion-induced memory trade-offs. Cogn. Emot. 24, 150–167 (2010).

61. Morehouse, A. B., Simon, K. C., Chen, P.-C. & Mednick, S. C. Vagal heart rate variability during rapid eye movement sleep reduces negative memory bias. Front. Behav. Neurosci. 19, (2025).

62. Mickley Steinmetz, K. R., Scott, L. A., Smith, D. & Kensinger, E. A. The effects of trauma exposure and posttraumatic stress disorder (PTSD) on the emotion-induced memory trade-off. Front. Integr. Neurosci. 6, (2012).

63. de Zambotti, M., Willoughby, A. R., Sassoon, S. A., Colrain, I. M. & Baker, F. C. Menstrual Cycle-Related Variation in Physiological Sleep in Women in the Early Menopausal Transition. J. Clin. Endocrinol. Metab. 100, 2918–2926 (2015).

64. Matsushima, M. & Takeichi, M. Effects of Intraventricular Implantation of Crystalline Estradiol Benzoate on the Sleep-Wakefulness Orcadian Rhythm of Ovariectomized Rats. Psychiatry Clin. Neurosci. 44, 111–121 (1990).

65. Pawlyk, A. C., Alfinito, P. D., Johnston, G. H. & Deecher, D. C. Subchronic 17α-ethinyl estradiol differentially affects subtypes of sleep and wakefulness in ovariectomized rats. Horm. Behav. 53, 217–224 (2008).

66. Tyng, C. M., Amin, H. U., Saad, M. N. M. & Malik, A. S. The Influences of Emotion on Learning and Memory. Front. Psychol. 8, 1454 (2017).

67. Pessoa, L. On the relationship between emotion and cognition. Nat. Rev. Neurosci. 9, 148–158 (2008).

68. Zhang, Q., Liu, X., An, W., Yang, Y. & Wang, Y. Recognition memory of neutral words can be impaired by task-irrelevant emotional encoding contexts: behavioral and electrophysiological evidence. Front. Hum. Neurosci. 9, (2015).

69. Faul, L. & LaBar, K. S. Mood-congruent memory revisited. Psychol. Rev. 130, 1421– 1456 (2023).

70. Chepenik, L. G., Cornew, L. A. & Farah, M. J. The influence of sad mood on cognition. Emotion 7, 802–811 (2007).

71. Kuehner, C. Why is depression more common among women than among men? Lancet Psychiatry 4, 146–158 (2017).

72. Halbreich, U., Borenstein, J., Pearlstein, T. & Kahn, L. S. The prevalence, impairment, impact, and burden of premenstrual dysphoric disorder (PMS/PMDD). Psychoneuroendocrinology 28 **Suppl 3**, 1–23 (2003).

73. Reilly, T. J. et al. The prevalence of premenstrual dysphoric disorder: Systematic review and meta-analysis. J. Affect. Disord. 349, 534–540 (2024).

74. Vining, R. F., McGinley, R. A. & McGinley, R. A. Hormones in Saliva. CRC Crit. Rev. Clin. Lab. Sci. 23, 95–146 (1986).

75. Bull, J. R. et al. Real-world menstrual cycle characteristics of more than 600,000 menstrual cycles. Npj Digit. Med. 2, 1–8 (2019).

76. Agnew, H. W., Webb, W. B. & Williams, R. L. The First Night Effect: An Eeg Study of Sleep. Psychophysiology 2, 263–266 (1966).

77. Simon, K. C. et al. Study protocol for within-subject tracking of sleep, cognition, mood, and daily functioning across the menstrual cycle, including in-lab and remote monitoring. Rev. Women’s Health (2026).

78. Jasper, H. Report of the committee on methods of clinical examination in electroencephalography. Electroencephalogr. Clin. Neurophysiol. 10, 370–375 (1958).

79. Berry, R., et al. The AASM Manual for the Scoring of Sleep and Associated Events: Rules, Terminology and Technical Specifications, Version 2.4. Am. Acad. Sleep Med. www.aasmnet.org (2017).

80. Malerba, P., Whitehurst, L. & Mednick, S. C. The space-time profiles of sleep spindles and their coordination with slow oscillations on the electrode manifold. Sleep 45, zsac132 (2022).

81. Dimitrov, T., He, M., Stickgold, R. & Prerau, M. J. Sleep spindles comprise a subset of a broader class of electroencephalogram events. Sleep 44, zsab099 (2021).

82. Lang, P., J., Bradly, M., J. & Cuthbert, B., N. International Affective Picture System (IAPS): Technical Manual and Affective Ratings. vol. 1 (NIMH Center for the Study of Emotion and Attention, 1997).

83. Pustejovsky, J. E. & Tipton, E. Small-Sample Methods for Cluster-Robust Variance Estimation and Hypothesis Testing in Fixed Effects Models. J. Bus. Econ. Stat. 36, 672–683 (2018).

84. Benjamini, Y. & Hochberg, Y. On the Adaptive Control of the False Discovery Rate in Multiple Testing With Independent Statistics. J. Educ. Behav. Stat. 25, 60–83 (2000).

