## Supplemental Materials for "Menstrual Cycle Dynamics Shape Sleep Spindle Expression and Emotional Memory Consolidation"

#### Table of Contents



- Table S1. Participant Demographics and Sleep Architecture (pg. 2)
- Menstrual Cycle Re-Classification Details (pg. 2)
- Table S2. Relative Hormone Levels Across the Menstrual Cycle (pg. 3)
- Relative Sleep Spindle Density Across the Menstrual Cycle (pg. 4-5)
  - Table S3. Relative Sleep Spindle Density Across the Menstrual Cycle (pg. 4)
  - Figure S1. Relative spindle density across the menstrual cycle (pg. 5)
- Frontal and Central Regions Spindle Comparison (pg. 5)
- Covariates Analysis (pg. 5)
- Table S4. Relative Sleep Spindle Density and Ovarian Hormones: Across-Cycle Contrasts and Within-Cycle Correlations (pg. 6)
- Figure S2. Schematic of key variables plotted by experimental visit timing (pg. 7)
- Baseline (Test 1) Differences in Emotional Memory (pg. 8)
  - Table S5. Baseline (Test 1) Emotional Memory Across the Menstrual Cycle (pg. 8)
- Menstrual Cycle Modulation of Overnight Emotional Memory Trade-off (pg. 8, 10-11)
  - Table S6. Overnight Emotional Hit and False Alarm Rate Across the Menstrual Cycle (pg. 8)
  - Figure S3. Relative Overnight Emotional Memory Trade-off Across the Menstrual Cycle and Associations with Relative Spindle Density (pg. 10-11)
- Table S7. Relation Between Relative Ovarian Sex Hormones and the Overnight Emotional Memory Trade-off Across the Menstrual Cycle (pg. 9)
- Table S8. Main Effects for NREM Spindle Density and the Overnight Emotional Memory Trade-off (d’) Across the Menstrual Cycle (pg.9)
- Relation Between Relative N2 and N3 Spindle Density and the Overnight Emotional Memory Trade-off Across the Menstrual Cycle (pg. 12-13)
  - Table S9. Effects of N2 and N3 Spindle Fluctuations Across and Within the Menstrual Cycle on Relative Overnight Emotional Memory Trade-off (pg. 13)
- Overnight Change in Negative and Neutral Emotional Pictures Task (EPT) Performance Across the Menstrual Cycle (pg. 13-14)
  - Table S10. Overnight Change in Negative and Neutral Emotional Pictures Task (EPT) Variables Across the Menstrual Cycle (pg. 14)
  - Figure S4. Relative Emotional Pictures Task (EPT) Overnight Change Across the Menstrual Cycle (pg. 14)
- Relations Between Negative and Neutral Emotional Pictures Task (EPT) Performance and NREM Spindle Density (pg. 15)
  - Table S11. Emotional Pictures Task (EPT) Performance in Relation to Spindle Density Across the Menstrual Cycle (pg. 15)
- Relative Sigma Power Across the Menstrual Cycle (pg. 16-17)
  - Figure S5. Relative Sigma Levels Across the Menstrual Cycle (pg. 16)
  - Table S12. Relative Sigma Power Across the Menstrual Cycle (pg. 17)

**Table S1**. **Participant Demographics and Sleep Architecture**. *Note*. N = Count; M = Mean; SD = Standard Deviation; SE = Standard Error.

| **Participant Demographics** | | | | |
|---|---|---|---|---|
| **Characteristic** | **N** | **% of Total** | **M** | **SD** |
| **Age (years)** | — | — | 24.3 | 4.3 |
| **Ethnicity** | 69 | — | — | — |
| Asian | 33 | 47.83 | — | — |
| Black or African American | 1 | 1.45 | — | — |
| Latina | 16 | 23.19 | — | — |
| White | 14 | 20.29 | — | — |
| More than one ethnicity | 4 | 5.80 | — | — |
| American Indian / Alaska Native | 1 | 1.45 | — | — |
| **Menstrual cycle length (days)** | — | — | 29.71 | 4.25 |
| **Sleep Architecture by Cycle (Mean ± SE, % TST)** | | | | |
| **Menstrual Phase** | **N1 (% TST)** | **N2 (% TST)** | **N3 (% TST)** | **REM (% TST)** |
| **MS** | 3.27 ± 0.41 | 54.89 ± 0.94 | 20.09 ± 0.94 | 21.75 ± 0.67 |
| **PO** | 3.06 ± 0.33 | 54.53 ± 1.01 | 21.54 ± 0.82 | 20.21 ± 0.82 |
| **ML** | 3.19 ± 0.38 | 53.92 ± 1.22 | 21.35 ± 0.91 | 20.52 ± 0.78 |
| **LL** | 3.02 ± 0.27 | 55.26 ± 0.97 | 20.90 ± 0.92 | 20.81 ± 0.77 |

#### Menstrual Cycle Re-Classification Details

Although our scheduling system was highly structured and generally effective, some participants who initially reported regular cycles displayed longer or irregular cycles during study monitoring, including delayed menses, later-than-expected or absent ovulation, or both. To address this, we implemented a two-phase systematic validation process to ensure all experimental visits were confirmed before being included into analyses. Phase 1 was the initial classification used to schedule experimental visits based on the information available during each participant’s active involvement in the study (i.e., positive ovulation test results, the date of last menstrual period, and usual menstrual cycle length). Following study completion, Phase 2 confirmed or revised (if needed) the initial phase assignments. During this stage, 10 experimental visits were reassigned to a different menstrual phase and 12 visits were excluded because the available evidence did not support the intended phase classification. When needed, we applied the same classification criteria used in Phase 1 in conjunction with the additional information on the onset of the subsequent menstrual period. When a positive ovulation test was not recorded, we additionally examined hormone measurements to assess whether the observed levels were consistent with the expected hormonal patterns reported in the literature. Participants whose hormone profiles did not support the expected menstrual phase were excluded from the relevant analyses (n=12). Thus, all visits included in the analyses underwent both initial classification for scheduling (Phase 1) and subsequent review for phase confirmation (Phase 2). For more details, see this study’s protocol paper (77).

**Table S2**. **Relative Hormone Levels Across the Menstrual Cycle**. *Note*. $\beta$ = regression coefficient; SE = standard error. MS = menses; PO = peri-ovulatory; ML = mid-luteal; LL = late luteal. Bold values indicate $p_{adj} < .05$.

| | **Estradiol** | | | | **Progesterone** | | | | **Testosterone** | | | |
|---|---|---|---|---|---|---|---|---|---|---|---|---|
| **Contrast** | $\beta$ | ***SE*** | $p$ | $p_{adj}$ | $\beta$ | ***SE*** | $p$ | $p_{adj}$ | $\beta$ | ***SE*** | $p$ | $p_{adj}$ |
| PO − MS | **.655** | **.203** | **.002** | **.006** | .205 | .187 | .278 | .278 | .339 | .252 | .188 | .436 |
| ML − MS | **.741** | **.214** | **.001** | **.006** | **1.122** | **.182** | **<.001** | **<.001** | -.135 | .250 | .596 | .715 |
| LL − MS | .409 | .222 | .072 | .111 | **.707** | **.180** | **<.001** | **<.001** | .041 | .220 | .852 | .852 |
| ML − PO | .085 | .195 | .663 | .663 | **.916** | **.173** | **<.001** | **<.001** | -.474 | .245 | .062 | .370 |
| LL − PO | -.247 | .216 | .261 | .313 | **.502** | **.195** | **.013** | **.019** | -.299 | .237 | .218 | .436 |
| LL − ML | -.332 | .181 | .074 | .111 | -.415 | .205 | .050 | .060 | .175 | .245 | .480 | .715 |

**Table S3. Relative Sleep Spindle Density Across the Menstrual Cycle.** *Note*. $\beta$ = regression coefficient; SE = standard error. MS = menses; PO = peri-ovulatory; ML = mid-luteal; LL = late luteal. N2 = NREM stage 2; N3 = NREM stage 3. Bold values indicate $p_{adj} < .05$.

| | **Fronto-Central** | | | | **Frontal** | | | | **Central** | | | | **Parietal** | | | | **Occipital** | | | |
|---|---|---|---|---|---|---|---|---|---|---|---|---|---|---|---|---|---|---|---|---|
| **Contrast** | $\beta$ | ***SE*** | $p$ | $p_{adj}$ | $\beta$ | ***SE*** | $p$ | $p_{adj}$ | $\beta$ | ***SE*** | $p$ | $p_{adj}$ | $\beta$ | ***SE*** | $p$ | $p_{adj}$ | $\beta$ | ***SE*** | $p$ | $p_{adj}$ |
| **N2 Spindle Density** | | | | | | | | | | | | | | | | | | | | |
| PO − MS | .024 | .155 | .876 | .876 | .118 | .147 | .426 | .426 | −.182 | .165 | .275 | .412 | −.262 | .174 | .139 | .287 | −.153 | .174 | .387 | .805 |
| ML − MS | **.696** | **.156** | **<.001** | **<.001** | **.749** | **.155** | **<.001** | **<.001** | .382 | .175 | .033 | .066 | .073 | .174 | .675 | .810 | .049 | .171 | .772 | .862 |
| LL − MS | .285 | .190 | .139 | .208 | **.498** | **.198** | **.014** | **.028** | −.042 | .195 | .830 | .830 | −.229 | .192 | .240 | .360 | −.119 | .190 | .537 | .805 |
| ML − PO | **.671** | **.173** | **<.001** | **<.001** | **.630** | **.177** | **<.001** | **.002** | **.564** | **.175** | **.002** | **.012** | .335 | .177 | .063 | .278 | .202 | .190 | .292 | .805 |
| LL − PO | .261 | .202 | .202 | .242 | .379 | .191 | .052 | .078 | .139 | .188 | .461 | .553 | .033 | .199 | .866 | .866 | .033 | .193 | .862 | .862 |
| LL − ML | −.411 | .182 | .028 | .056 | −.252 | .181 | .171 | .205 | −.425 | .191 | .030 | .066 | −.302 | .192 | .122 | .278 | −.169 | .202 | .408 | .805 |
| **N3 Spindle Density** | | | | | | | | | | | | | | | | | | | | |
| PO − MS | .068 | .162 | .673 | .673 | .045 | .161 | .777 | .777 | .129 | .170 | .450 | .540 | .090 | .189 | .635 | .832 | .047 | .188 | .800 | .800 |
| ML − MS | **.807** | **.159** | **<.001** | **<.001** | **.753** | **.168** | **<.001** | **<.001** | **.625** | **.179** | **<.001** | **.005** | .432 | .172 | .015 | .090 | .438 | .197 | .030 | .090 |
| LL − MS | .275 | .185 | .142 | .213 | .334 | .189 | .083 | .124 | .162 | .186 | .385 | .540 | .074 | .189 | .694 | .832 | .155 | .188 | .411 | .598 |
| ML − PO | **.738** | **.173** | **<.001** | **<.001** | **.707** | **.187** | **<.001** | **.001** | **.495** | **.168** | **.004** | **.012** | .341 | .190 | .077 | .154 | .390 | .173 | .028 | .090 |
| LL − PO | .206 | .183 | .264 | .316 | .288 | .176 | .107 | .128 | **.033** | .183 | .857 | .857 | −.016 | .174 | .929 | .929 | .107 | .158 | .499 | .598 |
| LL − ML | **−.533** | **.178** | **.004** | **.008** | **−.419** | **.166** | **.014** | **.028** | **−.463** | **.190** | **.018** | **.036** | −.358 | .185 | .058 | .154 | −.283 | .191 | .145 | .290 |

**Figure S1. Relative spindle density across the menstrual cycle.** Mean z-scored (± SEM) spindle density in N2 (grey) and N3 (black) across the menstrual cycle. For each participant, spindle density values were z-scored across that participant’s visits, such that a value of 0 represents the participant’s mean level across visits. Negative y-axis values indicate spindle density below the participant’s mean (i.e., fewer spindles), whereas positive values indicate spindle density above their mean (i.e., more spindles). Asterisks indicate statistically significant differences across visits (*$p_{adj} < .05$, **$p_{adj} < .01$, ***$p_{adj} < .001$). Dark gray dashed line represents the zero-axis line.

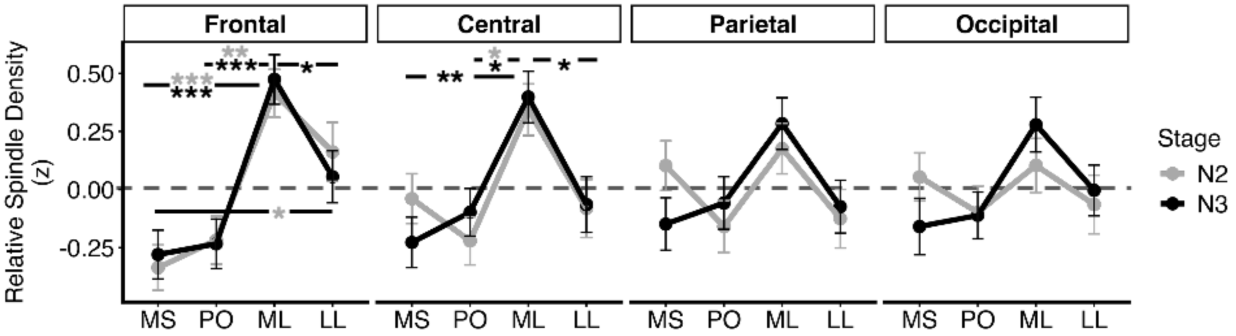


#### Frontal and Central Regions Spindle Comparison

We assessed differences in frontal and central spindle density separately for N2 and N3 sleep. Linear models were fit predicting standardized spindle density from region (frontal vs. central). To account for non-independence of observations within participants, cluster-robust standard errors were computed using a CR2 estimator with participant ID as the clustering variable. Statistical inference was based on Satterthwaite-adjusted degrees of freedom, and all tests were two-sided. There was no significant difference in spindle density between frontal and central regions during N2 ($\beta = -1.78 \times 10^{-11}$, $SE = 2.82 \times 10^{-11}$, $t(58.7) = -.629$, $p = .531$) or N3 sleep ($\beta = -1.27 \times 10^{-09}$, $SE = 1.26 \times 10^{-09}$, $t(58.8) = -1.01$, $p = .316$).

#### Covariates Analysis

*Methods*: To examine whether individual participant characteristics influenced the relation between N2 spindle density and emotional memory consolidation, we tested four candidate covariates: SHS total score (sleep hygiene), CESD total score (depressive symptoms), PSS total score (perceived stress), and DERS total score (emotion regulation difficulties). For each z-scored outcome measure (d’, false alarms, and hit rate), we fitted linear models including the spindle density × cycle interaction, and added each covariate individually, one at a time, to assess whether they significantly improved model fit. Models were compared using ANOVA for nested models, and changes in adjusted $R^2$ were recorded. The primary reference level for menstrual was set to MS, yet the overall results did not change when the other menstrual phases were used as the reference group.

*Results*: Adding each covariate separately did not significantly improve model fit for any outcome. For overnight memory precision (d’), adjusted $R^2$ values changed minimally after including covariates: SHS (base $R^2$: 0.047 to model with covariates $R^2$: 0.043, $p = 0.592$), CESD (0.047 to 0.042, $p = 0.932$), PSS (0.047 to 0.042, $p = 0.967$), and DERS (0.047 to 0.042, $p = 0.933$). Similarly, for overnight memory bias (false alarms), adjusted $R^2$ values were unaffected: SHS (0.044 to 0.038, $p = 0.751$), CESD (0.044 to 0.038, $p = 0.880$), PSS (0.044 to 0.038, $p = 0.912$), and DERS (0.044 to 0.038, $p = 0.938$). Finally, for overnight memory accuracy (hits), there were also negligible changes: SHS (0.063 to 0.059, $p = 0.617$), CESD (0.063 to 0.058, $p = 0.878$), PSS (0.063

to 0.058, $p = 1.00$), and DERS (0.063 to 0.058, $p = 0.973$). Overall, none of the covariates - sleep hygiene, depressive symptoms, perceived stress, or emotion regulation difficulties - significantly modified the relation between spindle density and emotional memory outcomes across the menstrual cycle.

**Table S4. Relative Sleep Spindle Density and Ovarian Sex Hormones: Across-Cycle Contrasts and Within-Cycle Correlations.** *Note*. Across-cycle contrasts are pairwise comparisons between menstrual cycle phases ($\beta$ = regression coefficient; SE = standard error). Within-cycle correlations are Pearson correlations between hormone levels and spindle density within each phase. Contrast column lists the cycle-phase contrast (Across) and Phase column lists the phase label (Within) on the same row. MS = menses; PO = peri-ovulatory; ML = mid-luteal; LL = late-luteal. N2 = NREM stage 2; N3 = NREM stage 3. Bold values indicate $p_{adj} < .053$.

| | | **Across-Cycle Contrasts** | | | | | | | | | **Within-Cycle Correlations** | | | | | | | |
|---|---|---|---|---|---|---|---|---|---|---|---|---|---|---|---|---|---|---|
| | | **N2 Spindle Density** | | | | **N3 Spindle Density** | | | | | **N2 Spindle Density** | | | | **N3 Spindle Density** | | | |
| **Hormone** | **Contrast** | $\beta$ | ***SE*** | $p$ | $p_{adj}$ | $\beta$ | ***SE*** | $p$ | $p_{adj}$ | ***Phase*** | $r$ | ***95% CI*** | $p$ | $p_{adj}$ | $r$ | ***95% CI*** | $p$ | $p_{adj}$ |
| *Progesterone* | PO − MS | .569 | .240 | .033 | .099 | .335 | .238 | .182 | .218 | MS | **−.335** | **[−.604, .004]** | **.053** | **.053** | −.325 | [−.597, .015] | .060 | .060 |
| | ML − MS | **.766** | **.228** | **.004** | **.024** | **.848** | **.246** | **.004** | **.024** | PO | .156 | [−.176, .458] | .353 | .408 | −.071 | [−.386, .259] | .678 | .678 |
| | LL − MS | .322 | .256 | .227 | .340 | .341 | .227 | .153 | .218 | ML | .338 | [−.006, .611] | .054 | .108 | .355 | [.014, .623] | .042 | .084 |
| | ML − PO | .197 | .289 | .502 | .502 | .513 | .257 | .060 | .168 | LL | −.057 | [−.402, .304] | .764 | .764 | −.063 | [−.408, .299] | .739 | .739 |
| | LL − PO | −.247 | .261 | .355 | .426 | .006 | .250 | .978 | .978 | | | | | | | | | |
| | LL − ML | −.445 | .245 | .085 | .170 | −.507 | .278 | .084 | .168 | | | | | | | | | |
| *Estradiol* | PO − MS | .213 | .216 | .333 | .099 | −.013 | .174 | .942 | .942 | MS | **−.413** | **[−.659, −.087]** | **.015** | **.030** | **−.388** | **[−.642, −.057]** | **.023** | **.046** |
| | ML − MS | .565 | .208 | .014 | .084 | **.629** | **.187** | **.003** | **.015** | PO | −.141 | [−.444, .193] | .408 | .408 | **−.407** | **[−.646, −.096]** | **.012** | **.024** |
| | LL − MS | .242 | .219 | .279 | .334 | **.031** | .198 | .875 | .942 | ML | .207 | [−.130, .502] | .225 | .225 | .254 | [−.081, .538] | .133 | .133 |
| | ML − PO | .352 | .273 | .210 | .334 | **.642** | **.211** | **.005** | **.015** | LL | −.103 | [−.431, .249] | .568 | .764 | −.303 | [−.585, .046] | .087 | .174 |
| | LL − PO | .029 | .244 | .905 | .905 | .043 | .204 | .831 | .942 | | | | | | | | | |
| | LL − ML | −.323 | .264 | .232 | .334 | **−.599** | **.225** | **.013** | **.026** | | | | | | | | | |

**Figure S2. Schematic of key variables plotted by experimental visit timing**. Mean z-scored (± SEM) spindle density (black bars), estradiol (green bars), progesterone (blue bars), and testosterone (purple bars) are shown relative to the menstrual event associated with each study visit (i.e., menses onset or positive ovulation). The four menstrual phases associated with each study visit (menses, peri-ovulatory, mid-luteal, and late-luteal) are delineated by black vertical dotted lines. Days with data from only a single participant were excluded. For the menses visit, values are plotted relative to menses onset. For the peri-ovulatory, mid-luteal, and late-luteal visits, values are plotted relative to the closest confirmed positive ovulation.

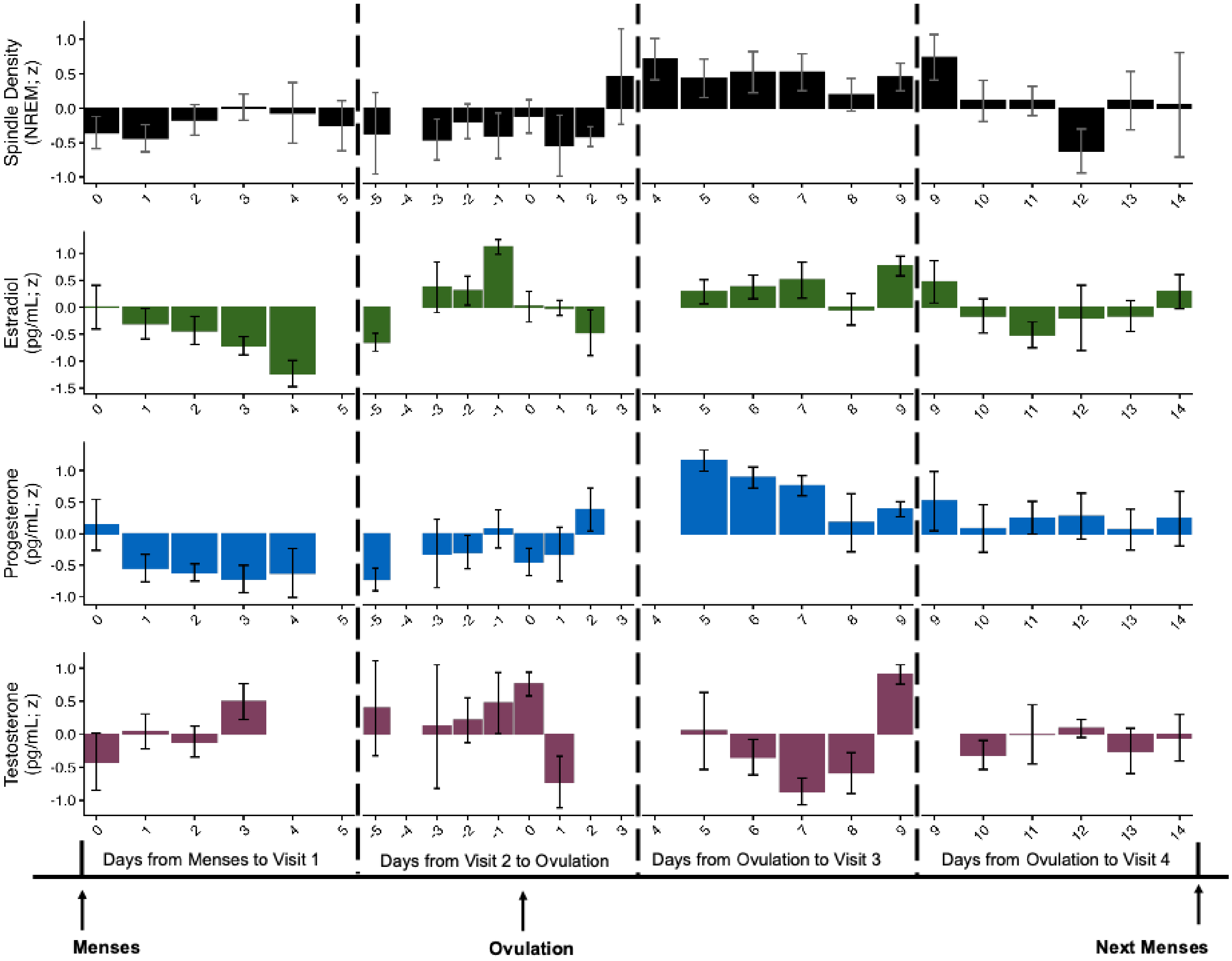

#### Baseline (Test 1) Differences in Emotional Memory

We did not find a significant overall effect of menstrual phase on baseline d’ for negative ($F(3, 53.1) = .011$, $p = .998$) or neutral ($F(3, 53.1) = 1.84$, $p = .151$). We also did not find a significant overall effect of menstrual phase on baseline false alarm rate for negative ($F(3, 53.1) = .141$, $p = .935$) or neutral ($F(3, 53.1) = 1.18$, $p = .327$). Similarly, we did not find a significant overall effect of menstrual phase on baseline hit rate for negative ($F(3, 53.1) = .258$, $p = .855$) or neutral ($F(3, 53.1) = .536$, $p = .659$). Additionally, pairwise contrasts revealed no significant baseline differences across the menstrual cycle for d', false alarms, or hit rate, for either negative or neutral stimuli (all $p$’s $> .067$), indicating no reliable baseline differences for either negative or neutral stimuli across the menstrual cycle. See Table S5 for full results.

**Table S5. Baseline (Test 1) emotional memory across the menstrual cycle**. *Note*. $\beta$ = regression coefficient; SE = standard error. MS = menses; PO = peri-ovulatory; ML = mid-luteal; LL = late luteal.

| **Test 1** | ***Negative (d’)*** | | | ***Neutral (d’)*** | | | ***Negative (Hits)*** | | | ***Neutral (Hits)*** | | | ***Negative (FA)*** | | | ***Neutral (FA)*** | | |
|---|---|---|---|---|---|---|---|---|---|---|---|---|---|---|---|---|---|---|
| **Contrast** | $\beta$ | ***SE*** | $p$ | $\beta$ | ***SE*** | $p$ | $\beta$ | ***SE*** | $p$ | $\beta$ | ***SE*** | $p$ | $\beta$ | ***SE*** | $p$ | $\beta$ | ***SE*** | $p$ |
| PO − MS | -.001 | .182 | .999 | -.028 | .164 | .867 | .128 | .171 | .456 | -.081 | .135 | .555 | .014 | .154 | .923 | -.034 | .139 | .813 |
| ML − MS | .023 | .196 | .906 | .246 | .148 | .103 | .106 | .176 | .545 | .060 | .120 | .616 | .094 | .164 | .565 | -.210 | .138 | .136 |
| LL − MS | -.008 | .189 | .968 | -.024 | .172 | .892 | .141 | .170 | .410 | -.066 | .133 | .628 | -.007 | .161 | .967 | -.060 | .161 | .711 |
| ML − PO | .023 | .187 | .902 | .274 | .147 | .067 | -.022 | .162 | .895 | .141 | .126 | .270 | .080 | .169 | .638 | -.177 | .127 | .171 |
| LL − PO | -.008 | .185 | .968 | .004 | .183 | .982 | .012 | .157 | .935 | .015 | .155 | .921 | -.022 | .180 | .906 | -.027 | .145 | .854 |
| LL − ML | -.031 | .168 | .856 | -.271 | .152 | .082 | .034 | .164 | .835 | -.126 | .135 | .356 | -.102 | .177 | .569 | .149 | .114 | .199 |

#### Menstrual Cycle Modulation of Overnight Emotional Hit Rate and False Alarm Rate

We did not find an overall effect of menstrual phase on the overnight emotional hit rate ($F(3, 53.1) = 1.43$, $p = .244$), and no pairwise contrasts reached significance ($p$’s $> .085$). Similarly, for false alarms, we did not find an overall effect of menstrual phase ($F(3, 53.1) = .345$, $p = .793$), and no pairwise contrasts reached significance ($p$’s $> .351$). See Table S6 and Figure S3 (B-C) for the full results.

**Table S6**. **Overnight Emotional Hit and False Alarm Rate Across the Menstrual Cycle.** *Note*. $\beta$ = regression coefficient; SE = standard error. MS = menses; PO = peri-ovulatory; ML = mid-luteal; LL = late luteal.

| | **Overnight Emotional Memory Trade-off** | | | | | |
|---|---|---|---|---|---|---|
| | ***Hits*** | | | ***False Alarms*** | | |
| **Contrast** | $\beta$ | ***SE*** | $p$ | $\beta$ | ***SE*** | $p$ |
| PO − MS | .292 | .182 | .085 | -.128 | .191 | .421 |
| ML − MS | .001 | .192 | .963 | .039 | .194 | .918 |
| LL − MS | .233 | .169 | .197 | -.001 | .185 | .869 |
| ML − PO | -.291 | .198 | .105 | .167 | .183 | .351 |
| LL − PO | -.060 | .174 | .580 | .127 | .184 | .518 |
| LL − ML | .231 | .195 | .243 | -.040 | .186 | .787 |

**Table S7. Relation Between Relative Ovarian Sex Hormones and the Overnight Emotional Memory Trade-off Across the Menstrual Cycle**

| **Overnight Emotional Memory Tradeoff** | **Estrogen** | | | | | | | | |
|---|---|---|---|---|---|---|---|---|---|
| | | **Across-Cycle Comparisons** | | | | **Within-Cycle Correlations** | | | |
| | **Comparison** | $\beta$ | $SE$ | $p$ | $p_{adj}$ | ***Phase*** | $r$ | $95\%\ CI$ | $p$ |
| | PO − MS | -.053 | .286 | .855 | .957 | MS | .083 | [-.267, .415] | .643 |
| | ML − MS | -.406 | .259 | .138 | .408 | PO | .025 | [-.305, .351] | .881 |
| | LL − MS | -.040 | .216 | .856 | .957 | ML | -.261 | [-.543, .074] | .124 |
| | ML − PO | -.353 | .269 | .204 | .408 | LL | .041 | [-.306, .380] | .817 |
| | LL − PO | .013 | .241 | .957 | .957 | | | | |
| | LL − ML | .365 | .251 | .159 | .408 | | | | |
| | **Progesterone** | | | | | | | | |
| | | **Across-Cycle Comparisons** | | | | **Within-Cycle Correlations** | | | |
| | **Comparison** | $\beta$ | $SE$ | $p$ | $p_{adj}$ | ***Phase*** | $r$ | $95\%\ CI$ | $p$ |
| | PO − MS | .047 | .300 | .876 | .876 | MS | -.194 | [-.503, .161] | .281 |
| | ML − MS | .100 | .320 | .758 | .876 | PO | -.164 | [-.467, .174] | .340 |
| | LL − MS | -.121 | .231 | .610 | .876 | ML | -.115 | [-.440, .238] | .526 |
| | ML − PO | .052 | .324 | .871 | .876 | LL | **-.398** | **[-.659, -.050]** | **.026** |
| | LL − PO | -.169 | .260 | .526 | .876 | | | | |
| | LL − ML | -.222 | .281 | .441 | .876 | | | | |

**Table S8. Main Effects for NREM Spindle Density and the Overnight Emotional Memory Trade-off (d’) Across the Menstrual Cycle**

| | **Main Effects** | $\beta$ | $SE$ | $p$ |
|---|---|---|---|---|
| **Overnight Emotional Memory Trade-off** | NREM Spindle Density (MS) | .312 | .151 | .048 |
| | NREM Spindle Density (PO) | -.339 | .147 | .031 |
| | NREM Spindle Density (ML) | -.324 | .178 | .085 |
| | NREM Spindle Density (LL) | .053 | .120 | .658 |
| | PO − MS | .202 | .212 | .346 |
| | ML − MS | .157 | .212 | .462 |
| | LL − MS | .187 | .184 | .317 |
| | ML − PO | -.044 | .226 | .844 |
| | LL − PO | -.015 | .174 | .929 |
| | LL − ML | .029 | .197 | .882 |

**Figure S3. Relative Overnight Emotional Memory Trade-off Across the Menstrual Cycle and Associations with Relative Spindle Density**. Z-scored menstrual phase (x-axis) and overnight emotional memory (y-axis) for d’ (A), false alarms (B), and hits (C) are shown. Values greater than 0 on the y-axis (red shading) represent a bias towards greater negative information compared with neutral. Whereas values below 0 on the y-axis (light blue shading) represent a bias towards greater neutral information compared with negative. Black error bars represent ± SEM, and grey lines are individual trajectories. There were no significant differences across the menstrual cycle for overnight emotional memory trade-off (A-C). Panels D-I depict the associations between z-scored spindle density (x-axis) and overnight emotional memory trade-off (y-axis) for d’ (N2: D; N3: E), false alarms (N2: F; N3: G), and hits (N2: H; N3: I) during each menstrual phase. Values on the x-axis below 0 represent lower spindle density, or fewer spindles, whereas values above 0 represent greater spindle density, or more spindles. Significant correlations within each menstrual phase are displayed within panels, while differences in slopes across menstrual phases are indicated above the plots by black lines. Solid lines within the plots show linear fits and shading shows the 95% confidence interval. Asterisks indicate statistically significant differences across visits (*$p < .05$).

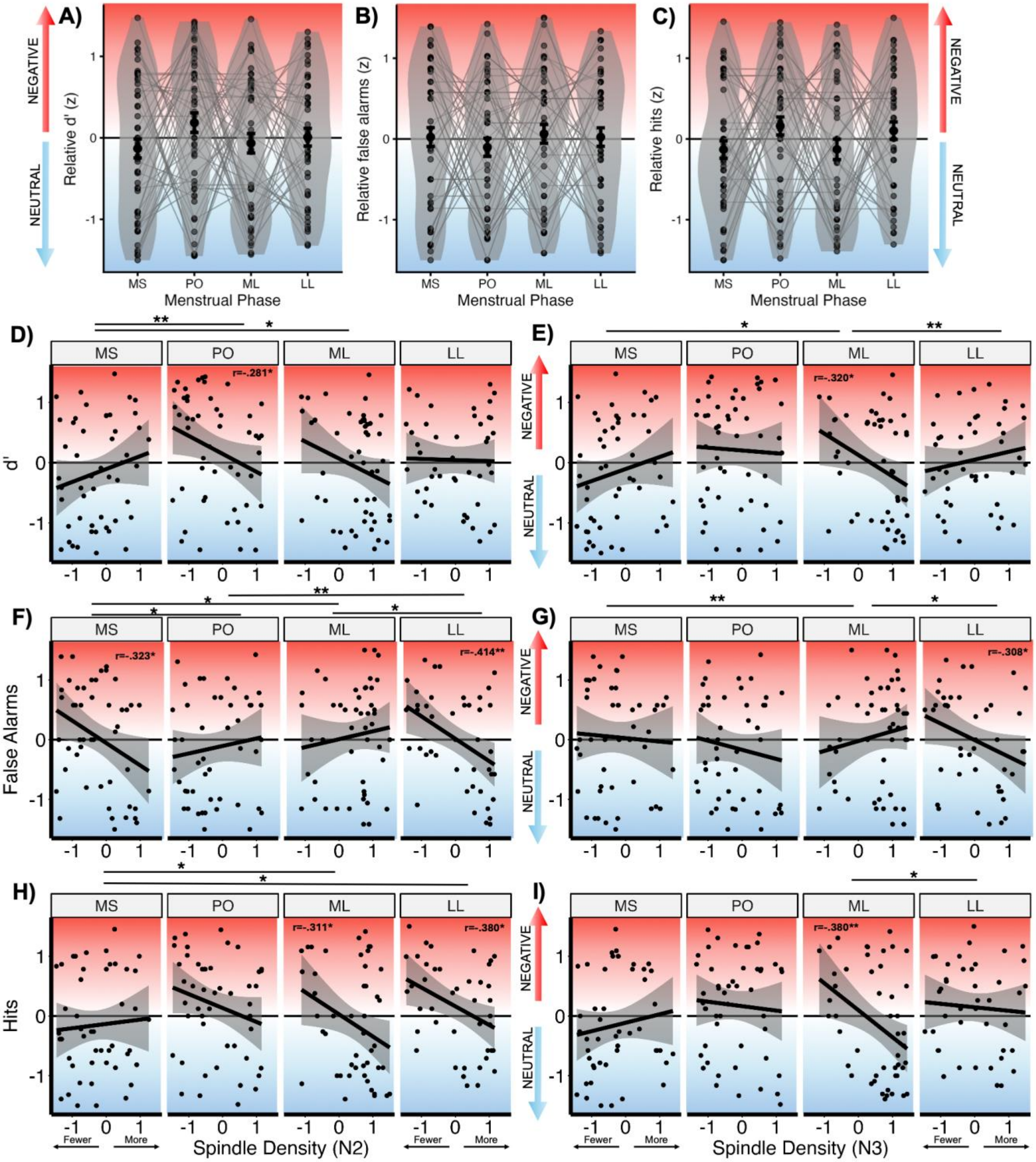

A)
NEGATIVE
NEUTRAL
Relative d' (z)
1
0
-1
MS PO ML LL
Menstrual Phase
B)
Relative false alarms (z)
1
0
-1
MS PO ML LL
Menstrual Phase
C)
Relative hits (z)
1
0
-1
MS PO ML LL
Menstrual Phase
NEGATIVE
NEUTRAL
D)
**
*
MS PO ML LL
r=-.281*
d'
1
0
-1
-1 0 1 -1 0 1 -1 0 1 -1 0 1
E)
*
**
NEGATIVE
NEUTRAL
MS PO ML LL
r=-.320*
1
0
-1
-1 0 1 -1 0 1 -1 0 1 -1 0 1
F)
**
*
*
*
MS PO ML LL
r=-.323*
r=-.414**
False Alarms
1
0
-1
-1 0 1 -1 0 1 -1 0 1 -1 0 1
G)
**
*
NEGATIVE
NEUTRAL
MS PO ML LL
r=-.308*
1
0
-1
-1 0 1 -1 0 1 -1 0 1 -1 0 1
H)
*
*
MS PO ML LL
r=-.311*
r=-.380*
Hits
1
0
-1
-1 0 1 -1 0 1 -1 0 1 -1 0 1
Fewer More
Spindle Density (N2)
Fewer More
I)
*
NEGATIVE
NEUTRAL
MS PO ML LL
r=-.380**
1
0
-1
-1 0 1 -1 0 1 -1 0 1 -1 0 1
Fewer More
Spindle Density (N3)
Fewer More

#### Relation Between Relative N2 and N3 Spindle Density and the Overnight Emotional Memory Trade-off Across the Menstrual Cycle

See Figure S3 D-I and Table S9 for full results of the associations between spindle density and overnight emotional memory trade-off for d’, hit rate, and false alarm rate across the menstrual cycle and within each menstrual phase.

### *d'*

N2: The overall menstrual phase by N2 spindle interaction was significant ($F(3, 38.1) = 2.94$, $p = .045$) and pairwise contrasts showed the spindle–memory relation differed between PO and MS ($\beta = -.497$, $p = .010$; Figure S3D) and ML and MS ($\beta = -.517$, $p = .015$). Within-phase correlations clarified the direction: spindles were non-significantly negatively associated with overnight emotional memory bias during the high-hormone phases PO ($r = -.270$, $p = .058$) and ML ($r = -.257$, $p = .068$), suggesting that greater spindle density predicted more precise neutral (vs. negative) memory. The pattern reversed non-significantly during MS ($r = .184$, $p = .199$), and no relation emerged during LL ($r = .008$, $p = .955$).

N3: The overall menstrual phase by N3 spindle interaction was significant ($F(3, 35.7) = 3.14$, $p = .037$) and pairwise contrasts showed the spindle–memory relation differed between ML and MS ($\beta = -.578$, $p = .017$; Figure S3E) and LL and ML ($\beta = .544$, $p = .004$; Figure S3E); all other contrasts were non-significant (all p's $> .115$). Only ML showed a significant within-phase correlation ($r = -.320$, $p = .022$), indicating a bias toward more precise neutral than negative memory with greater N3 spindle density.

##### *False Alarms*

N2: We did find a significant overall menstrual phase by N2 spindle interaction ($F(3, 36.8) = 4.56$, $p = .008$). Contrasts showed differences between PO and MS ($\beta = .505$, $p = .025$; Figure S3F), ML and MS ($\beta = .501$, $p = .021$), LL and PO ($\beta = -.520$, $p = .007$), and LL and ML ($\beta = -.516$, $p = .018$). During high-hormone phases PO ($r = .133$, $p = .366$) and ML ($r = .115$, $p = .428$), spindles showed non-significant positive associations with false alarms (bias toward treating negative items as familiar); during low/falling-hormone phases MS ($r = -.323$, $p = .025$) and LL ($r = -.414$, $p = .005$), the association was significantly negative (more generalized neutral representations).

N3: The overall menstrual phase by N3 spindle interaction was not significant ($F(3, 34.1) = 1.96$, $p = .138$), though a significant difference emerged between LL and ML ($\beta = -.457$, $p = .024$; Figure S3G); no other contrasts were significant (all p's $> .126$). Within LL, N3 density was significantly negatively correlated with false alarm bias ($r = -.308$, $p = .045$), suggesting greater density biases toward overgeneralizing neutral over negative images.

##### *Hit Rate*

N2: The overall menstrual phase by N2 spindle interaction was not significant ($F(3, 37) = 1.92$, $p = .143$), though contrasts showed a significant ML–MS difference ($\beta = -.451$, $p = .034$; Figure S3H) and a LL–MS difference ($\beta = -.395$, $p = .047$); all others were non-significant (all p's $> .096$), suggesting the N2 spindles–hit rate relation is fairly stable across phases. N2 spindle density correlated negatively with hits in LL ($r = -.380$, $p = .011$) and ML ($r = -.311$, $p = .029$), non-significantly in PO ($r = -.264$, $p = .063$), and was near zero in MS ($r = .065$, $p = .655$).

N3: The overall menstrual phase by N3 spindle interaction was significant ($F(3, 34.9) = 3.16$, $p = .036$), and contrasts revealed differences between ML and MS ($\beta = -.598$, $p = .004$; Figure S3I) and LL and ML ($\beta = .381$, $p = .041$); all others were non-significant (all p's $> .101$). N3 spindle density correlated negatively with hits only in ML ($r = -.380$, $p = .007$); MS ($r = .133$, $p = .361$), PO ($r = -.097$, $p = .503$), and LL ($r = -.088$, $p = .578$) were non-significant.

**Table S9. Effects of N2 and N3 spindle fluctuations across and within the menstrual cycle on relative overnight emotional memory trade-off**. *Note*. Across-cycle contrasts are pairwise comparisons between menstrual cycle phases ($\beta$ = regression coefficient; SE = standard error). Within-cycle correlations are Pearson correlations between overnight emotional memory trade-off and spindle density within each phase. Contrast column lists the cycle-phase contrast (Across) and Phase column lists the phase label (Within) on the same row. MS = menses; PO = peri-ovulatory; ML = mid-luteal; LL = late-luteal. N2 = NREM stage 2; N3 = NREM stage 3. Bold values indicate $p < .05$.

| | | **Across-Cycle Contrasts** | | | | | | | **Within-Cycle Correlations** | | | | | |
|---|---|---|---|---|---|---|---|---|---|---|---|---|---|---|
| | | **N2 Spindle Density** | | | **N3 Spindle Density** | | | | **N2 Spindle Density** | | | **N3 Spindle Density** | | |
| **EPT** | **Contrast** | $\beta$ | ***SE*** | $p$ | $\beta$ | ***SE*** | $p$ | ***Phase*** | $r$ | ***95% CI*** | $p$ | $r$ | ***95% CI*** | $p$ |
| *d’* | PO – MS | **-.497** | **.185** | **.010** | -.236 | .249 | .351 | MS | .184 | [-.099, .440] | .199 | .182 | [-.101, .439] | .203 |
| | ML – MS | **-.517** | **.203** | **.015** | **-.578** | **.230** | **.017** | PO | -.270 | [-.510, .010] | .058 | -.030 | [-.305, .251] | .839 |
| | LL – MS | -.207 | .186 | .276 | -.033 | .172 | .852 | ML | -.257 | [-.497, .020] | .068 | **-.320** | **[-.547, -.049]** | **.022** |
| | ML – PO | -.020 | .189 | .917 | -.342 | .210 | .115 | LL | .008 | [-.286, .301] | .955 | .205 | [-.093, .471] | .175 |
| | LL – PO | .290 | .193 | .140 | .203 | .208 | .335 | | | | | | | |
| | LL – ML | .310 | .198 | .126 | **.544** | **.176** | **.004** | | | | | | | |
| *Hits* | PO – MS | -.338 | .197 | .096 | -.247 | .231 | .294 | MS | .065 | [-.220, .340] | .655 | .133 | [-.154, .399] | .361 |
| | ML – MS | **-.451** | **.204** | **.034** | **-.598** | **.195** | **.004** | PO | -.264 | [-.505, .016] | .063 | -.097 | [-.365, .187] | .503 |
| | LL – MS | **-.395** | **.191** | **.047** | -.217 | .193 | .271 | ML | **-.311** | **[-.544, -.032]** | **.029** | **-.380** | **[-.597, -.110]** | **.007** |
| | ML – PO | -.113 | .198 | .574 | -.352 | .222 | .123 | LL | **-.380** | **[-.611, -.090]** | **.011** | -.088 | [-.378, .219] | .578 |
| | LL – PO | -.057 | .167 | .736 | .029 | .210 | .888 | | | | | | | |
| | LL – ML | .055 | .198 | .779 | **.381** | **.179** | **.041** | | | | | | | |
| *False Alarms* | PO – MS | **.505** | **.217** | **.025** | -.073 | .194 | .710 | MS | **-.323** | **[-.556, -.042]** | **.025** | -.064 | [-.342, .224] | .665 |
| | ML – MS | **.501** | **.215** | **.026** | .235 | .212 | .276 | PO | .133 | [-.157, .402] | .366 | -.130 | [-.399, .160] | .379 |
| | LL – MS | -.014 | .220 | .950 | -.221 | .202 | .284 | ML | .115 | [-.171, .384] | .428 | .143 | [-.143, .409] | .323 |
| | ML – PO | -.005 | .217 | .983 | .308 | .195 | .126 | LL | **-.414** | **[-.635, -.129]** | **.005** | **-.308** | **[-.556, -.007]** | **.045** |
| | LL – PO | **-.520** | **.183** | **.007** | -.148 | .210 | .487 | | | | | | | |
| | LL – ML | **-.516** | **.207** | **.018** | **-.457** | **.192** | **.024** | | | | | | | |

#### Overnight Change in Negative and Neutral Emotional Pictures Task (EPT) Performance Across the Menstrual Cycle

Omnibus tests indicated that menstrual cycle phase did not significantly predict overnight changes in EPT performance in either negative or neutral d' (negative: $F(3, 53.1) = 0.44$, $p = .72$; neutral: $F(3, 53.1) = 0.78$, $p = .50$), false alarms (negative: $F(3, 53.1) = 0.13$, $p = .93$; neutral: $F(3, 53.1) = 1.06$, $p = .37$), or hit rate (negative: $F(3, 53.1) = 0.37$, $p = .77$; neutral: $F(3, 53.1) = 0.64$, $p = .59$). Consistent with these omnibus results, no pairwise contrasts between menstrual cycle phases reached statistical significance (see Table S10A and Figure S4). All pairwise comparisons were non-significant for both negative and neutral stimuli for d’ (all p’s $\geq .14$), hits (all p’s $\geq .19$), and false alarms (all p’s $\geq .12$). Overall, there were no differences across the menstrual cycle in the z-scored overnight negative or neutral memory.

**Table S10. Overnight change in negative and neutral Emotional Pictures Task (EPT) variables across the menstrual cycle**. *Note*. $\beta$ = regression coefficient; SE = standard error. MS = menses; PO = peri-ovulatory; ML = mid-luteal; LL = late luteal.

| **A)** | ***Memory*** | | | | | | | | | | | | | | | | | |
|---|---|---|---|---|---|---|---|---|---|---|---|---|---|---|---|---|---|---|
| | ***Negative (d’)*** | | | ***Neutral (d’)*** | | | ***Negative (Hits)*** | | | ***Neutral (Hits)*** | | | ***Negative (FA)*** | | | ***Neutral (FA)*** | | |
| **Contrast** | $\beta$ | ***SE*** | $p$ | $\beta$ | ***SE*** | $p$ | $\beta$ | ***SE*** | $p$ | $\beta$ | ***SE*** | $p$ | $\beta$ | ***SE*** | $p$ | $\beta$ | ***SE*** | $p$ |
| PO − MS | .059 | .192 | .758 | -.212 | .184 | .255 | .076 | .180 | .672 | -.086 | .192 | .659 | -.034 | .172 | .845 | .131 | .173 | .453 |
| ML − MS | -.166 | .210 | .433 | -.260 | .173 | .141 | -.116 | .207 | .580 | -.018 | .174 | .920 | .074 | .187 | .692 | .212 | .164 | .201 |
| LL − MS | .007 | .177 | .966 | -.169 | .184 | .363 | .046 | .193 | .812 | -.240 | .181 | .194 | -.008 | .191 | .967 | -.051 | .185 | .788 |
| ML − PO | -.226 | .201 | .268 | -.048 | .179 | .792 | -.193 | .188 | .311 | .067 | .166 | .685 | .107 | .175 | .541 | .081 | .147 | .584 |
| LL − PO | -.053 | .165 | .754 | .042 | .198 | .830 | -.031 | .174 | .861 | -.155 | .188 | .417 | .025 | .165 | .875 | -.182 | .155 | .248 |
| LL − ML | .173 | .178 | .336 | .090 | .180 | .619 | .161 | .191 | .402 | -.222 | .189 | .247 | -.083 | .161 | .614 | -.263 | .167 | .122 |

| **B)** | ***Valence*** | | | | | | ***Arousal*** | | | | | |
|---|---|---|---|---|---|---|---|---|---|---|---|---|
| | ***Negative*** | | | ***Neutral*** | | | ***Negative*** | | | ***Neutral*** | | |
| **Contrast** | $\beta$ | ***SE*** | $p$ | $\beta$ | ***SE*** | $p$ | $\beta$ | ***SE*** | $p$ | $\beta$ | ***SE*** | $p$ |
| PO − MS | -.021 | .182 | .910 | .250 | .179 | .167 | **-.551** | **.187** | **.004** | -.263 | .184 | .160 |
| ML − MS | -.120 | .201 | .554 | -.037 | .199 | .856 | **-.378** | **.177** | **.037** | -.096 | .195 | .625 |
| LL − MS | -.072 | .188 | .705 | -.311 | .188 | .106 | **-.414** | **.198** | **.042** | **-.516** | **.192** | **.009** |
| ML − PO | -.100 | .203 | .626 | -.288 | .179 | .115 | .173 | .186 | .356 | .166 | .181 | .360 |
| LL − PO | -.052 | .206 | .805 | **-.562** | **.169** | **.001** | .137 | .192 | .478 | -.253 | .175 | .156 |
| LL − ML | .048 | .174 | .783 | -.274 | .212 | .203 | -.037 | .183 | .843 | **-.420** | **.200** | **.041** |

**Figure S4. Relative Emotional Pictures Task (EPT) overnight change across the menstrual cycle.**

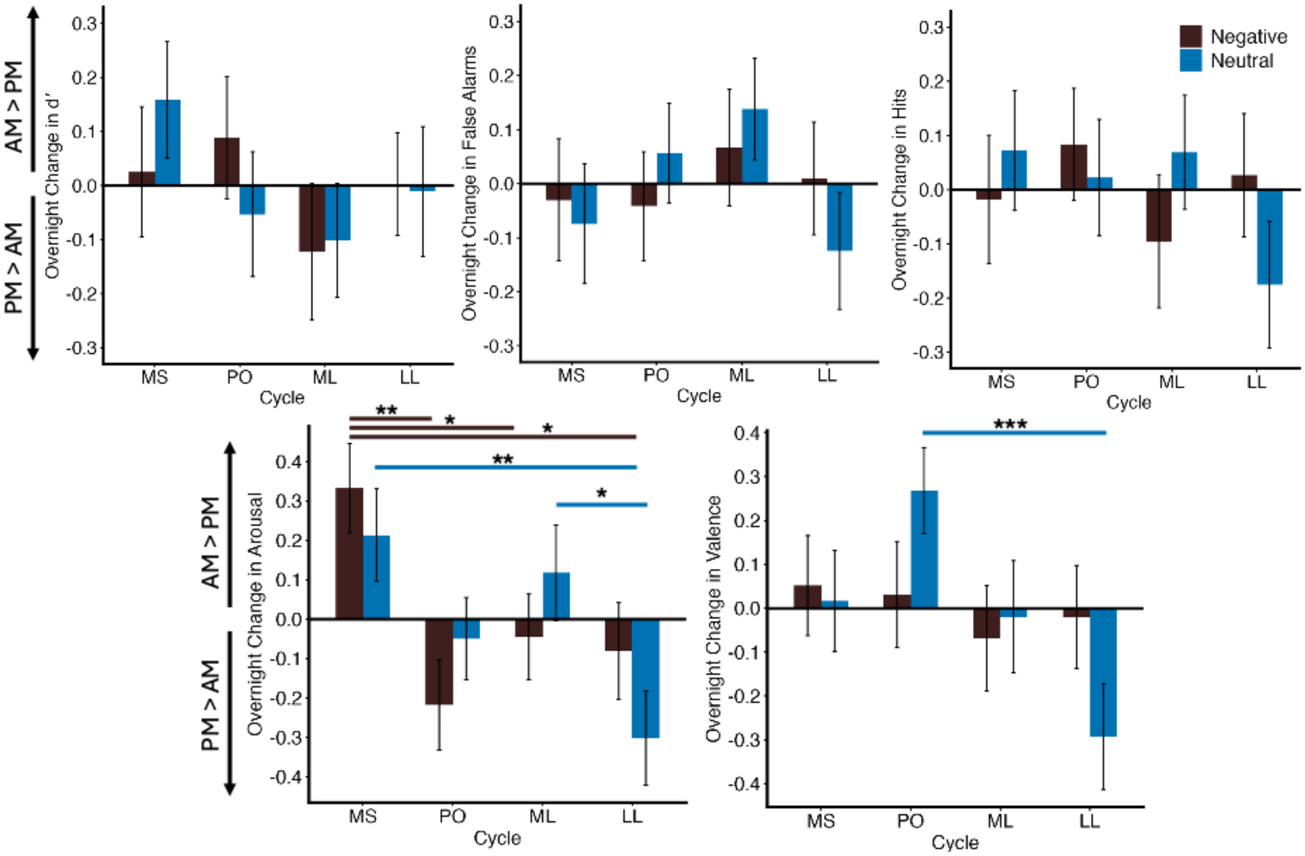

#### Relations Between Overnight Negative and Neutral Emotional Pictures Task (EPT) Performance and NREM Spindle Density

See Table S11 for full results of the associations between NREM spindle density and overnight emotional memory (d’, hit rate, false alarm rate) for negative and neutral information separately (z-scored) across the menstrual cycle and within each menstrual phase.

**Table S11. Emotional Pictures Task (EPT) performance in relation to spindle density across the menstrual cycle**. *Note*. Across-cycle contrasts are pairwise comparisons between menstrual cycle phases ($\beta$ = regression coefficient; SE = standard error). Within-cycle correlations are Pearson correlations between emotional memory performance and spindle density within each phase. Contrast column lists the cycle-phase contrast (Across) and Phase column lists the phase label (Within) on the same row. MS = menses; PO = peri-ovulatory; ML = mid-luteal; LL = late-luteal. Bold values indicate $p < .05$.

| | | | ***Negative (d’)*** | | | ***Neutral (d’)*** | | | ***Negative (Hits)*** | | | ***Neutral (Hits)*** | | | ***Negative (FA)*** | | | ***Neutral (FA)*** | | |
|---|---|---|---|---|---|---|---|---|---|---|---|---|---|---|---|---|---|---|---|---|
| **NREM Spindle Density** | | **Contrast** | $\beta$ | ***SE*** | $p$ | $\beta$ | ***SE*** | $p$ | $\beta$ | ***SE*** | $p$ | $\beta$ | ***SE*** | $p$ | $\beta$ | ***SE*** | $p$ | $\beta$ | ***SE*** | $p$ |
| | **Across-Cycle Contrasts** | PO − MS | **-.590** | **.214** | **.009** | .235 | .207 | .265 | **-.472** | **.216** | **.036** | -.055 | .205 | .792 | **.472** | **.210** | **.032** | -.443 | .252 | .091 |
| | | ML − MS | -.517 | .261 | .056 | .169 | .230 | .469 | **-.542** | **.251** | **.038** | .172 | .215 | .427 | .459 | .263 | .092 | -.466 | .272 | .100 |
| | | LL − MS | **-.415** | **.180** | **.027** | -.103 | .182 | .577 | **-.532** | **.206** | **.014** | .055 | .194 | .778 | .069 | .197 | .727 | -.132 | .224 | .562 |
| | | ML − PO | .072 | .225 | .749 | -.067 | .248 | .791 | -.071 | .202 | .732 | .227 | .237 | .346 | -.013 | .235 | .957 | -.024 | .239 | .923 |
| | | LL − PO | .174 | .186 | .356 | -.338 | .187 | .081 | -.061 | .184 | .745 | .109 | .185 | .559 | -.403 | .204 | .058 | .310 | .197 | .129 |
| | | LL − ML | .101 | .230 | .660 | -.272 | .220 | .227 | .009 | .225 | .965 | -.118 | .200 | .560 | -.391 | .244 | .122 | .333 | .231 | .161 |
| | | **Phase** | $r$ | ***CI*** | $p$ | $r$ | ***CI*** | $p$ | $r$ | ***CI*** | $p$ | $r$ | ***CI*** | $p$ | $r$ | ***CI*** | $p$ | $r$ | ***CI*** | $p$ |
| | **Within-Cycle Correlations** | MS | .247 | [-.036, .494] | .086 | -.024 | [-.311, .269] | .878 | .279 | [-.002, .520] | .051 | .118 | [-.182, .398] | .439 | -.170 | [-.447, .138] | .278 | **.469** | **[.176, .686]** | **.002** |
| | | PO | -.285 | [-.529, .003] | .052 | .185 | [-.118, .457] | .227 | -.156 | [-.421, .135] | .292 | .073 | [-.228, .362] | .635 | .269 | [-.050, .539] | .097 | .151 | [-.182, .453] | .371 |
| | | ML | -.176 | [-.435, .111] | .228 | .130 | [-.166, .406] | .386 | -.180 | [-.441, .110] | .222 | .283 | [-.011, .533] | .058 | .200 | [-.119, .482] | .215 | .117 | [-.210, .421] | .482 |
| | | LL | -.175 | [-.451, .133] | .263 | -.132 | [-.419, .179] | .405 | -.245 | [-.507, .061] | .114 | .197 | [-.122, .479] | .222 | -.147 | [-.446, .181] | .379 | **.462** | **[.153, .690]** | **.005** |

### Relative Sigma Power Across the Menstrual Cycle

*Methods*: We analyzed power spectra for the sigma (12–15 Hz) frequency band in NREM sleep. Power spectral density (PSD) was estimated using Welch’s method following band-pass filtering of re-referenced EEG data (0.16–35 Hz, zero-phase Butterworth filters). Two electrooculography and two electromyography channels were excluded. Artifact rejection was based on amplitude thresholding (±320 µV), with contaminated samples expanded by ±2 seconds and removed prior to spectral estimation. PSD was computed using Hanning windows with 50% overlap, where window length was chosen as the nearest power of two to four times the sampling frequency. Spectral estimation parameters were chosen to balance frequency resolution and variance reduction given the sampling rate and variable segment lengths. Band-limited power was obtained by integrating the PSD within the canonical frequency bands. Band power values were averaged within sleep stages, and distributions were cleaned using a ±3 SD criterion prior to computing final stage-specific means. We analyzed sigma power within individual regions: frontal (FP1, FPz, FP2, F3, Fz, F4, F7, F8), central (C3, T7, Cz, CPz, C4, T8), parietal (P7, P3, Pz, P4, P8), and occipital (O1, POz, O2). To examine variations across menstrual cycle phases, we then calculated relative sigma power for each subject using a z-score across their visits.

*Results*: We were able to confirm previous findings showing a peak in sigma power during the luteal phase. See Figure S5 and Table S12 for results of sigma power fluctuations across the menstrual cycle.

**Figure S5. Relative sigma levels across the menstrual cycle**.

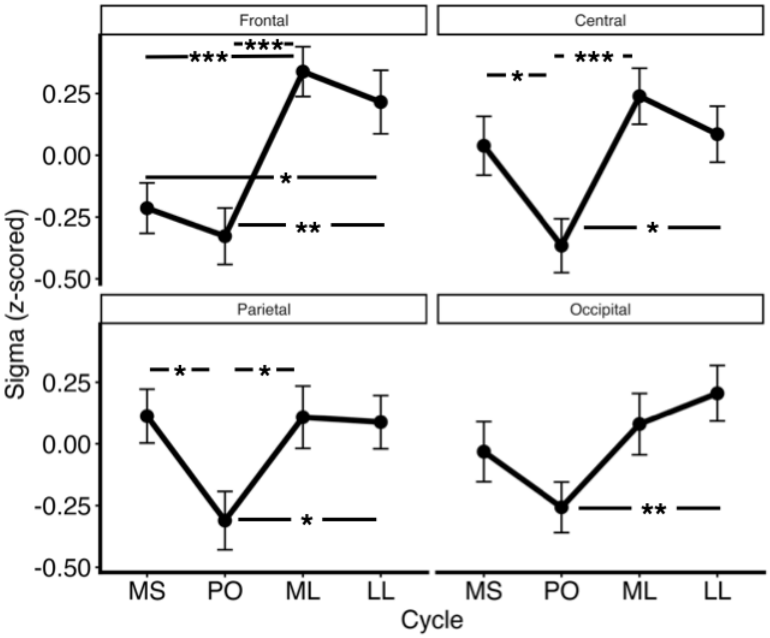

**Table S12**. **Relative Sigma Power Across the Menstrual Cycle**. *Note*. $\beta$ = regression coefficient; SE = standard error. MS = menses; PO = peri-ovulatory; ML = mid-luteal; LL = late luteal.

| | **Frontal** | | | **Central** | | | **Parietal** | | | **Occipital** | | |
| --- | --- | --- | --- | --- | --- | --- | --- | --- | --- | --- | --- | --- |
| **Contrast** | $\beta$ | ***SE*** | $p$ | $\beta$ | ***SE*** | $p$ | $\beta$ | ***SE*** | $p$ | $\beta$ | ***SE*** | $p$ |
| PO − MS | -.114 | .176 | .521 | **-.405** | **.196** | **.044** | **-.424** | **.194** | **.033** | -.226 | .192 | .245 |
| ML − MS | **.552** | **.154** | **<.001** | .200 | .191 | .300 | -.005 | .191 | .981 | .111 | .204 | .587 |
| LL − MS | **.429** | **.196** | **.032** | .046 | .185 | .801 | -.025 | .167 | .884 | .237 | .187 | .210 |
| ML − PO | **.666** | **.172** | **<.001** | **.604** | **.168** | **<.001** | **.419** | **.199** | **.039** | .337 | .174 | .058 |
| LL − PO | **.543** | **.201** | **.009** | **.451** | **.177** | **.013** | **.398** | **.179** | **.030** | **.462** | **.166** | **.007** |
| LL − ML | -.124 | .189 | .518 | -.154 | .191 | .427 | -.021 | .200 | .920 | .125 | .204 | .543 |
